# Hydrogen chemistry of the translating ribosome revealed at 1.3 Å

**DOI:** 10.64898/2026.12.11.773377

**Authors:** Emir Maldosevic, Kate M. O’Connor, Zhengyi Yang, Simone Mattei, John F. Atkins, Pascal Auffinger, Ahmad Jomaa

## Abstract

Peptide-bond formation and peptidyl-tRNA hydrolysis depend on hydrogen-bond networks and proton transfers within the ribosome, yet the hydrogen atoms underlying this chemistry have remained largely unresolved. In particular, it is unclear how the ribosome protects peptidyl-tRNA from premature hydrolysis between elongation steps. Here, we paused an *Escherichia coli* ribosome during elongation and determined its structure by cryo-EM at 1.3 Å. The map allowed us to assign more than 40,000 hydrogen atoms and identify protonated and anionic nucleobases. In the peptidyl transferase center, we resolved a protonated adenine in a universally conserved adenine–cytosine wobble pair which positions the CCA end of peptidyl-tRNA. This geometry disfavors peptide bond hydrolysis and supports a gating model for peptidyl-tRNA reactivity during elongation. This structure places experimentally resolved hydrogen atoms and distinct protonation states in the molecular description of translation mechanisms.

## INTRODUCTION

Protein synthesis relies on chemistry performed by ribosomal RNA (rRNA). Both peptide-bond formation and peptidyl-tRNA hydrolysis in the peptidyl transferase center (PTC) involve proton transfers, yet how protons move in this ribozyme^1^ has been debated for more than two decades^2^. A near-neutral pK_a_ measured for A_2451_ first suggested general acid-base catalysis^3^ before being attributed to pH-dependent conformational changes^4–6^. The 2’-OH of the terminal adenosine of the peptidyl-tRNA was proposed to relay protons during peptide-bond formation^7^ and to act as the nucleophile in the release-factor-mediated hydrolysis^8^, whereas an induced-fit rearrangement of the PTC was proposed to protect the peptidyl-tRNA from premature hydrolysis^9^. Next to the active site, the universally conserved A_2450_•C_2063_ pair was inferred to require a protonated adenine^10,11^. To date, none of these protons have been directly observed.

Hydrogens make up about 40% of ribosome atoms, but even the best-resolved ribosome structures^12–17^ are built from heavy-atom positions alone, overlooking the fact that these atoms cannot reliably define the orientations of rotatable hydroxyl, methyl or ammonium groups, or the protonation states of histidines and nucleobases. Hence, many interactions, including those formed by rare protonated or anionic nucleobases remain inferred rather than observed^18–20^.

Locating hydrogens by X-ray crystallography requires diffraction data at ∼1 Å resolution or better^21^ which remains beyond reach for ribosomes, whose highest-resolution X-ray structures are limited to 2.3-2.5 Å^22,23^. Neutron crystallography can directly resolve hydrogen and deuterium atoms^24^ but requires large, typically deuterated crystals that are impractical to obtain for ribosomal complexes. Cryo-EM offers a reliable alternative since hydrogens contribute relatively more to electron than to X-ray scattering^25,26^ and has allowed hydrogens to be visualized in apoferritin at 1.2-1.3 Å resolution^27–29^ and in photosystem II at 1.7 Å resolution^30^. Ribosomes are more challenging because of their size, asymmetry, compositional heterogeneity and intrinsic conformational dynamics. The best reconstruction so far reached 1.55 Å, but the absence of a defined pause during translation limited resolved details at the PTC and decoding center^16^. Therefore, no ribosome structure has yet combined a defined translation state with the resolution needed for a systematic assignment of hydrogen positions and protonation states.

Here, we combined an approach to pause an *Escherichia coli* ribosome at a defined site during translation with advanced cryo-EM data collection and processing to determine its structure at 1.3 Å resolution (**Fig. 1**). We assigned over 40,000 hydrogen atoms, distinguished both neutral histidine tautomers and their charged imidazolium form, and directly visualized nine charged rRNA nucleobases, including the protonated adenines of the universally conserved A^+^•C wobble pair in the PTC^10,11^ and a structurally similar A^+^•m□Cm wobble pair in the decoding center. In the PTC, the base triple ho C_2501_[A^+^_2450_•C_2063_], together with U_2585_, holds the peptidyl-tRNA in a conformation that disfavors premature hydrolysis while the A-site awaits the next aminoacyl-tRNA.

**Figure 1.**
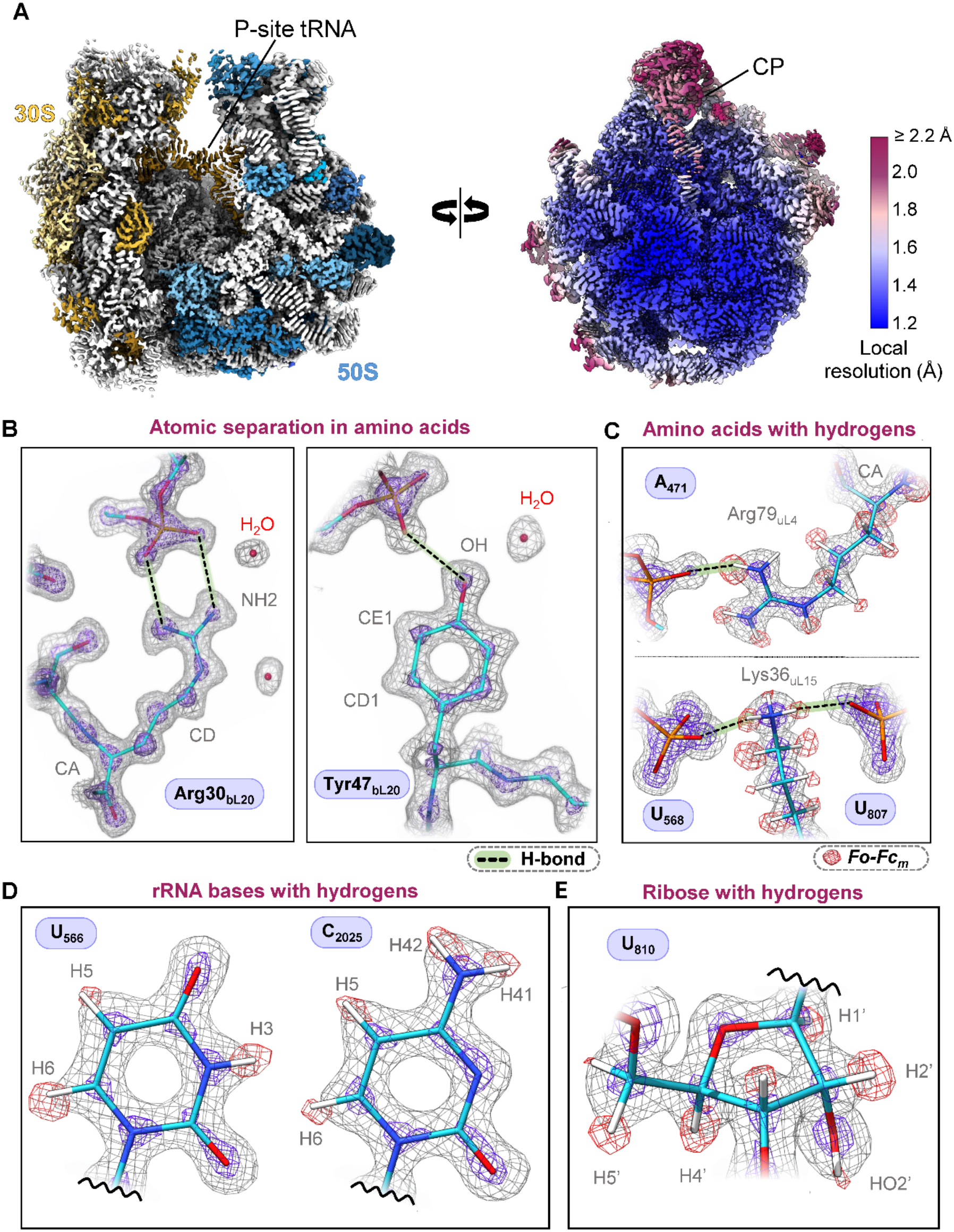
Visualizing atomic separation and hydrogens in a 1.3 Å translating ribosome structure. (A) Left, cryo-EM density map of the *E. coli* 70S ribosome colored by rRNA, gray; large-subunit ribosomal proteins, blue; small-subunit ribosomal proteins, yellow; tRNA, gold. Right, local-resolution estimate of the 50S subunit following focused refinement, determined at an FSC threshold of 0.143. CP: central protuberance. **(B)** Atomic separation in the highest-resolution regions of the 50S subunit. Isolated spherical densities (purple) correspond to individual atoms resolved. Sharpened cryo-EM maps are shown at high (purple) and low (transparent gray) thresholds. **(C)** Charged amino acid side chains interacting with the rRNA phosphate backbone. *Fo–Fc_m_* masked difference maps used to visualize hydrogen atoms are overlaid on the cryo-EM map as red mesh. **(D)** Distinct protonation patterns of uridine and cytidine nucleobases. **(E)** Ribose of an rRNA nucleotide highlighting the resolved sugar pucker conformation and hydrogens.

## RESULTS

### Achieving atomic resolution in a translating bacterial ribosome

Recent ribosome structures in the 1.64–2.50 Å resolution range have revealed principles of antibiotic interactions and the landscape of modified rRNA and r-protein residues involved in characteristic architectural motifs^12,14,17^, while a previous 1.55 Å structure of a translating *E. coli* ribosome^16^ enabled accurate modeling of ion coordination leading to a comprehensive set of binding rules for Mg^2+^ ions^31,32^. These structures include vacant ribosomes as well as ribosomes assembled with mRNA and tRNA. Many of the latter that contained tRNA or mRNA were not paused during translation and therefore lacked a nascent chain. Our previous translating ribosome structure also had no defined pausing point, which limited the analysis of the PTC mechanisms^16^.

To generate a precisely paused ribosome-nascent-chain complex (RNC), we exploited the translational bypassing cassette of bacteriophage T4 gene *60*^33,34^. Ribosomes translating T4 gene *60* mRNA bypass an untranslated coding gap and then resume translation at a downstream glycine (Gly) codon site while retaining peptidyl-tRNA. We omitted tryptophan (Trp) that comes after the glycine to pause the ribosome in a canonical translation elongation state after bypassing is complete and accumulate ribosomes with peptidyl-tRNA in the P-site and with an empty A-site (**Extended Data Fig. 1A**). Immunoblot analysis of the FLAG-tagged nascent chain translated from this mRNA revealed one major high-molecular-weight band corresponding to the tRNA-linked peptide confirming the success of our approach (**Extended Data Fig. 1B**). A TEV protease cleavage site positioned ∼60 amino acids from the pause site served as a “molecular tape measure” for selective elution of these complexes (**Extended Data Fig. 1C**).

An initial single-particle cryo-EM analysis of the paused ribosomes yielded a 1.48 Å reconstruction, already surpassing the 1.55 Å resolution of our previous structure (**Extended Data Fig. 2A-B).** However, we noted that the Fourier shell correlation (FSC) curve remained above the 0.143 threshold up to the physical Nyquist limit, suggesting that the reconstruction may be limited by image sampling (**Extended Data Fig. 2B**). Re-rendering the electron-event representation (EER) movies^35^ on a super-sampled grid and reprocessing them improved the reconstruction to 1.37 Å resolution which reached the physical limit of the applied objective aperture during data collection^36^ (**Extended Data Fig. 2C–F**).

To overcome this limitation, a second dataset was collected with the 100-µm objective aperture removed and at a higher magnification so that a higher resolution reconstruction could be accomplished (**Extended Data Fig. 3A**). Both improvements in ribosome sample homogeneity and imaging conditions resolved the 70S reconstruction at a global resolution of 1.3 Å (**Fig. 1A, Extended Data Fig. 3B-C, Table S1**). To further improve the local quality of the 30S and 50S subunits, we performed a focused refinement of each subunit after signal subtraction. This yielded a 1.6 Å and 1.3 Å reconstruction of the 30S and 50S subunits, respectively, with the best-resolved regions of the 50S core reaching 1.2 Å, which is close to physical Nyquist **(Fig. 1A, Extended Data Fig. 3D-E**).

The well-resolved anticodon nucleobases allowed us to identify the P-site tRNA as tRNA^Gly^ (**Extended Data Fig. 4**). Close inspection of the PTC further revealed that the P-site tRNA remained covalently linked to the nascent peptide with visible side chains for the first three C-terminal residues from the tRNA side (His-Asp-Gly; **Extended Data Fig. 5**), confirming that the ribosomes were captured during the translation elongation step and paused at the downstream Gly codon.

The resulting maps clearly show isolated heavy-atom densities in rRNA nucleobases and r-protein side chains, demonstrating that atomic resolution was reached in the best resolved regions (**Fig. 1B–E, Extended Data Fig. 6**). Intriguingly, we observed density bumps at positions expected for covalently bonded hydrogens directly in the sharpened cryo-EM maps (**Extended Data Fig. 7A, red arrowheads**), prompting a systematic examination of hydrogen positions.

### Hydrogen atoms resolved in the 1.3 Å ribosome

To analyze the hydrogen atom distribution, we calculated masked hydrogen-omit *Fo–Fc* difference maps (*Fo-Fc_m_;* **Extended Data Fig. 7A-B**) (see Methods). Positive difference peaks coincided with the hydrogen densities in the sharpened maps at the positions expected for non-mobile hydrogens associated with C-H and N-H groups. After a comprehensive analysis of the difference maps, we identified ∼10,000 and ∼36,000 hydrogens corresponding to 28% and 60% of those expected in the 30S and 50S subunits, respectively (**Table S2**).

Such densities were observed for both unmodified and modified nucleotides and amino acid residues (**Fig. 1C-E, Extended Data Fig. 8, Extended Data Fig. 9**), including hydrogen bond networks that stabilize r-protein and rRNA secondary structures as well as their interfaces (**Extended Data Fig. 10, Extended Data Fig. 11**). The resolved hydrogen patterns allowed us to readily distinguish uridine from cytidine nucleobases directly in the maps and independently of the RNA sequence (**Fig. 1D**). Further, the *Fo-Fc_m_* difference maps were useful for revealing alternate conformations of nucleobases and amino acid side chains (**Extended Data Fig. 12**), including a shift within a stack of residues in an rRNA helix near the PTC (**Extended Data Fig. 13**). Additionally, we could directly determine the orientation of Asn/Gln amide groups by direct observation of amide hydrogens (**Table S3**).

These hydrogen positions were then examined in the context of specific ribosomal interactions (**Fig. 2, Extended Data Fig. 14**). In Watson–Crick base pairs, hydrogen densities precisely matched the expected donor positions whereas the acceptor positions showed no density (**Fig. 2A**). The *Fo-Fc_m_* maps also resolved hydroxyl hydrogens of ribose 2′-OH groups hydrogen-bonded to O/N acceptors, including those involved in ribose zippers, allowing us to reliably assign their orientations (**Fig. 2B, Extended Data Fig. 11B**). Among many other examples, the maps provided extensive insights into how residue modifications reshape hydrogen-bonding patterns (**Fig. 2C**) and how solvent coordination stabilizes non-canonical base pairs (**Fig. 2D).**

**Figure 2.**
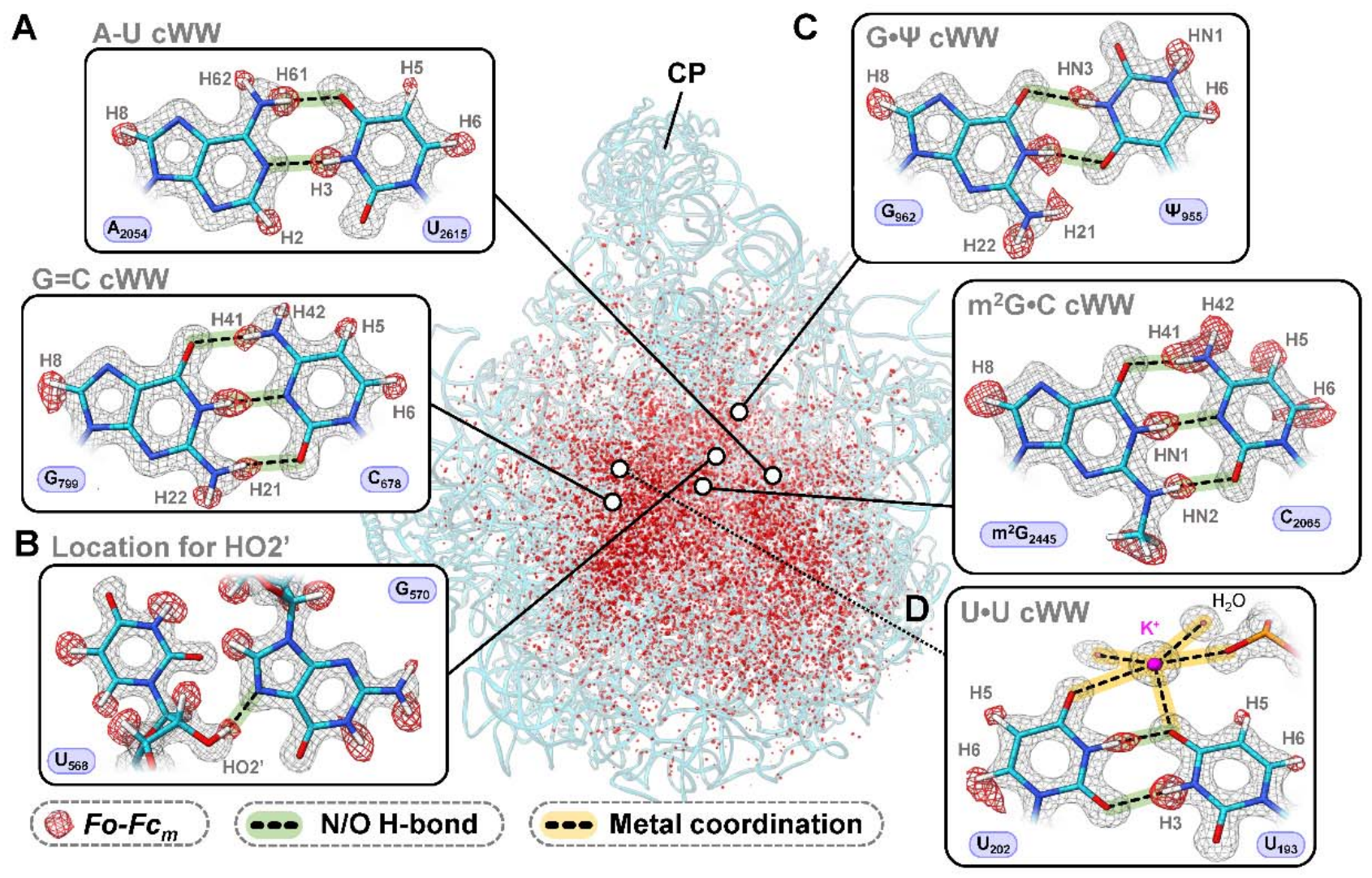
Hydrogens mediate diverse rRNA–rRNA interactions. The central panel shows *Fo–Fc_m_* difference densities overlaid on the 50S model. Insets highlight representative base-pairing interactions throughout the ribosome, with their approximate locations indicated by white circles. Sharpened maps are shown as transparent grey mesh; CP: central protuberance. **(A)** Visualization of hydrogen atoms in canonical A-U and G=C base pairs. **(B)** Example of a 2′-OH hydrogen oriented towards a guanine N7 atom. **(C)** Base pairing involving modified nucleotides. **(D)** K^+^ occupying a major-groove cleft of a cWW U•U wobble pair.

### Direct observation of histidine protonation states

The protonation states of rRNA nucleobases and amino acids can change depending on their local chemical environment^18,37^. Histidine is particularly sensitive to these effects because its imidazole ring has a pKa near 6.0. In its neutral form, histidine carries a single hydrogen on either ND1 or NE2 atoms. In lower-resolution structures, the tautomeric state can only be inferred from the presence or absence of local hydrogen-bond partners.

Here, the resolved hydrogen densities allowed us to unambiguously establish this distinction for about half of the histidine rings (**Fig. 3A; Table S3**). These alternative protonation states contribute to the widespread role of histidines in acid-base catalysis and phosphoryl-transfer reactions^38,39^. We also clearly identified several histidines carrying two N-H groups consistent with a positively charged imidazolium ring (**Fig. 3A**). These three distinct histidine protonation states support different structural roles within the ribosome (**Fig. 3B**).

**Figure 3.**
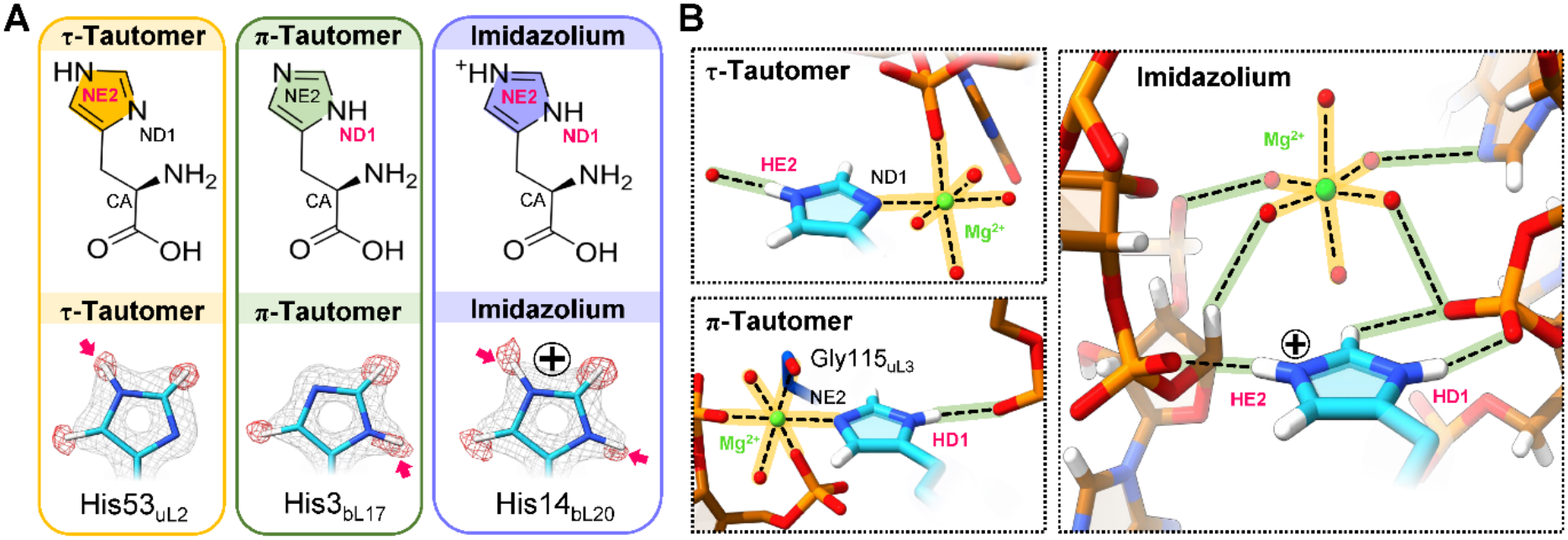
Histidine protonation states promote specific binding patterns within the ribosome. **(A)** Chemical diagrams of the three histidine protonation states observed in the ribosome (NE2, ND1 tautomers and a doubly protonated histidine). Beneath each diagram, *Fo– Fc_m_* density is overlaid on the sharpened cryo-EM map to highlight the observed hydrogen density. **(B)** Local interactions formed by the three histidine forms shown in (A) in uL2, bL17, and bL20.

### Direct visualization of protonated and anionic nucleobases

Unlike histidines, nucleobases have pK_a_ values farther from neutrality and are predominantly uncharged at physiological pH. Within structured RNA, however, local electrostatic and hydrogen-bonding environments can shift their pK_a_ values, favoring rare protonation states that stabilize specific structural motifs or participate in acid–base catalysis^18^. We therefore examined the resolved hydrogen densities in our maps for long-suspected altered protonation states in rRNA. Overall, we identified nine charged nucleobases (four anionic and five protonated) distributed across both subunits (**Fig. 4A**, **Table 1**).

**Figure 4.**
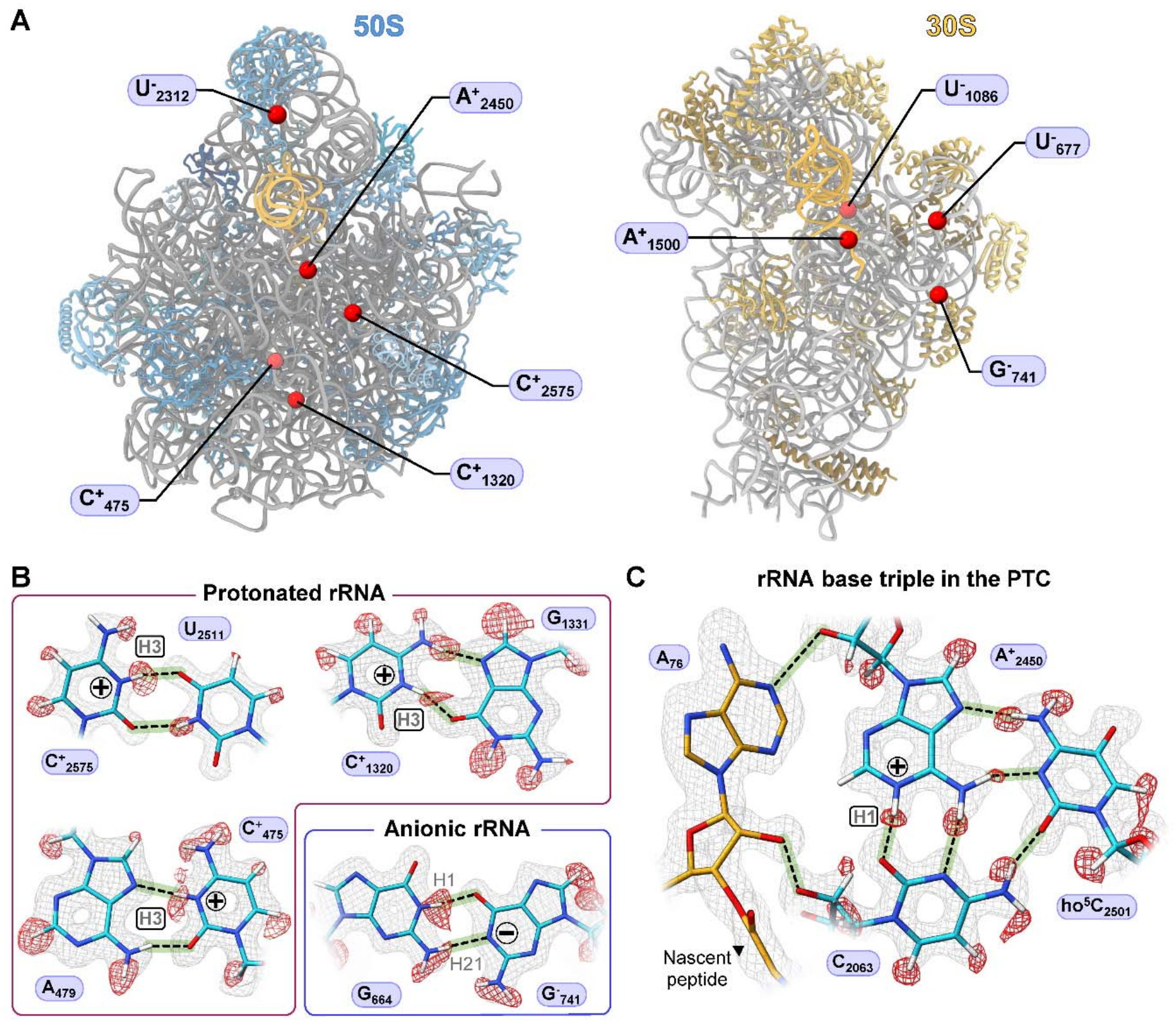
Charged nucleobases enable unique base pairing patterns. **(A)** Location of charged residues distributed across the 50S and 30S subunits. **(B)** Collection of N3 protonated cytidines involved in the formation of non-canonical C •U cWW, C^+^•G tWH, and C^+^•A tWH base pairs. A deprotonated guanine at the N1 position enables the formation of a non-canonical G •G cWW base pair. **(C)** A N1 protonated adenine is required to form a universally conserved ho^5^C•[A •C] base triple in the peptidyl transferase center (PTC). Composite map of the tRNA and PTC shown with different sharpening factors.

**Table 1.** List of identified protonated and anionic residues.

| **Subunit** | **Base pair** | **Type** | **B-factor** | **Location** |
|---|---|---|---|---|
| 30S | U<sup>-</sup><sub>677</sub>•G<sub>713</sub> | (-) cWW | 24.6/26.2 | h23 |
|  | G<sup>-</sup><sub>741</sub>•G<sub>664</sub> | (-) cWW | 19.4/20.8 | Central domain |
|  | U<sup>-</sup><sub>1086</sub>•G<sub>1099</sub> | (-) cWW | 33.4/33.5 | Domain III |
|  | A<sup>+</sup><sub>1500</sub>•4OC<sub>1402</sub> | (+) cWW wobble | 15.3/20.3 | Decoding center |
| 50S | C<sup>+</sup><sub>475</sub>•A<sub>479</sub> | (+) tWH | 18.4/18.0 | Domain I |
|  | C<sup>+</sup><sub>1320</sub>•G<sub>1331</sub> | (+) tWH | 14.4/11.9 | H50 |
|  | U<sup>-</sup><sub>2312</sub>•G<sub>2304</sub> | (-) cWW | 82.1/92.9 | CP |
|  | A<sup>+</sup><sub>2450</sub>•C<sub>2063</sub> | (+) cWW wobble | 11.6/13.4 | PTC |
|  | C<sup>+</sup><sub>2575</sub>•U<sub>2511</sub> | (+) cWW wobble | 10.4/10.6 | Near PTC |

In the 50S, two of these residues are in the PTC. For the C _2575_•U_2511_ pair, a clear hydrogen density supports N3 protonation, consistent with previous biochemical assays^19^ (**Fig. 4B**). In the 30S, by contrast, the absence of an N1 hydrogen density for G_741_ supports an anionic guanine and validates the formation of a G _741_•G_664_ cWW pair (**Fig. 4B**). Hydrogen densities for the other anionic pairs are less clear but show no density on the deprotonated nitrogens while density is seen for its hydrogen-bond partner.

In the PTC, immediately adjacent to the catalytic site, we observed a hydrogen density on N1 of A^+^_2450_, supporting its protonated form that allows for a universally conserved A^+^•C cWW wobble pair (**Fig. 4C**). This interaction was inferred from biochemical and structural studies about two decades ago^10,11,40^ in the first *Haloarcula marismortui* ribosome structures^1^. However, the proton itself had never been directly observed, so that, to our knowledge, all structures deposited in the PDB describe this interaction as a simple A•C wobble pair which obscures its mechanistic role in the PTC. Mutation of either nucleotide or replacement of the A•C wobble pair by an isosteric G•U pair alters PTC translation activity^10,11^, underscoring the importance of this pair for translation.

In more detail, the charged A^+^_2450_•C_2063_ pair forms a base triple with ho^5^C_2501_ whose architecture is conserved from bacteria to humans^14,17,41–43^ (**Fig. 4C, Extended Data Fig. 15**). Although the identity of the third nucleotide varies with the bacterial ho^5^C being replaced by an m^5^C in some eukaryotes. As an exception, an adenosine occupies the equivalent position in a divergent archaeal ribosome^43^ (**Extended Data Fig. 15**). Because the wobble geometry of this pair relies on an N_1_-H^+^···O_2_ hydrogen bond (**Fig. 4C**), this implies that the A^+^_2450_ protonation itself is therefore most likely a universal feature of the PTC of all ribosomes.

Recent studies further highlight the importance of preserving this local architecture suggesting that translation is hindered with this base triple disruption. So far, doxycycline is the only antibiotic identified that breaks this motif^44^ (**Extended Data Fig. 16**), while deletion of surrounding rRNA modifications leads to PTC misfolding that disrupts this triple as well^45^ (**Extended Data Fig. 17**) likely leading to a deprotonation of the A_2450_ base.

Finally, we characterized an A^+^_1500_•m^4^Cm_1402_ cWW wobble pair of the decoding center that involves a previously undocumented protonated adenine (**Extended Data Fig. 14B**). This pair is similar to the A^+^_2450_•C_2063_ observed in the PTC, highlighting the significant structural role of these protonated bases in forming the active sites of the ribosome in both subunits.

### A protonated base triple anchors the CCA end of the peptidyl-tRNA in the PTC

Our ribosome complex captures a paused elongation intermediate at atomic resolution, providing a view of how the peptidyl-tRNA is organized before accommodation of the next aminoacyl-tRNA. Within the PTC, the protonated ho^5^C_2501_•[A^+^_2450_•C_2063_] base triple positions the CCA end of the peptidyl-tRNA through hydrogen bonds to A_76_ (**Fig. 4C**, **Fig. 5A**). The density map, together with resolved hydrogens, allowed unambiguous assignment of the ribose geometry of the terminal adenosine and visualization of the ester linkage between its O3′ and the carboxyl terminus of the nascent chain.

**Figure 5.**
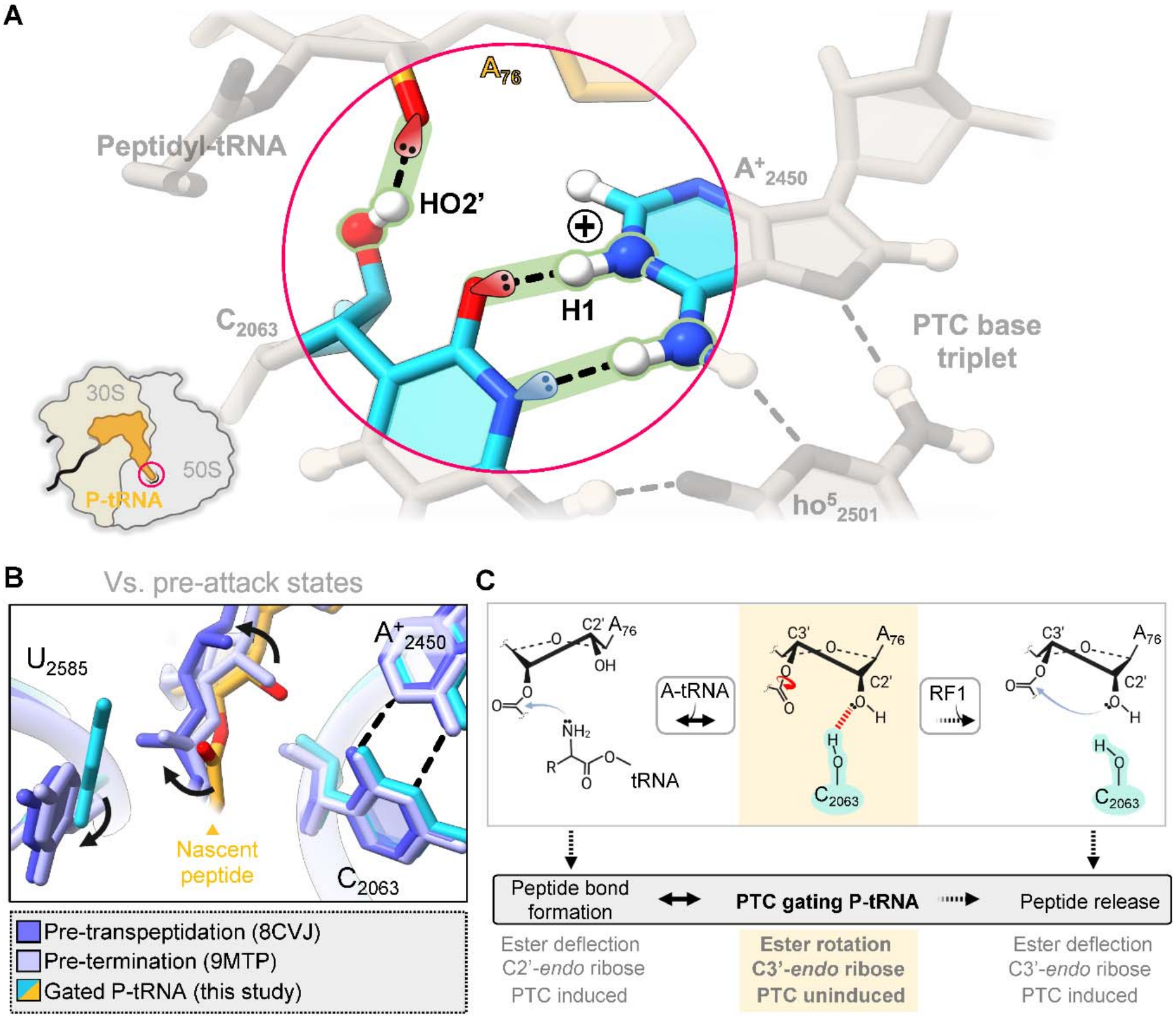
A proton network organizes the peptidyl-tRNA prior to PTC activation. **(A)** Close-up of the protonated adenosine within the PTC, highlighting the hydrogen-bonding network connecting A^+^_2450_, C_2063_, and A_76_ of the P-site peptidyl-tRNA. **(B)** Comparison of the peptidyl-tRNA trajectory and of the conformation of the mobile U_2585_ observed in this study with those in pre-transpeptidation (PDB 8CVJ) and pre-termination complexes (PDB 9MTP). **(C)** Schematic illustrating the major structural rearrangements of the peptidyl-tRNA proposed to protect the ester linkage before the next round of elongation or termination. The HO2’ in C_2063_ is inferred.

In our structure, the terminal A_76_ nucleotide adopts a *C3*′*-endo* ribose pucker, with its 2′-OH positioned close to the ester carbonyl and within reach for nucleophilic attack. This geometry differs markedly from that observed in a previously determined pre-attack complex containing a non-hydrolysable tRNA analog, which captures the PTC immediately before peptide-bond formation^46^ (**Fig. 5B**). In the pre-transpeptidation complex, A_76_ adopts a *C2*′*-endo* pucker, whereas in our paused ribosomes, the terminal adenosine of the peptidyl-tRNA lies closer to the protonated base triple. Notably, the 2’-OH group of the ribose displaces a water molecule that was observed in the pre-transpeptidation state **(Extended Data Fig. 18A)**. The ester-linked carbonyl of the nascent peptide is also rotated by approximately 70°, directing the carbonyl oxygen of the C-terminal Gly towards C_2063_.

We therefore asked why the proximity of the A_76_ 2′-OH to the ester carbonyl does not favor premature peptidyl-tRNA hydrolysis. Recent structures of release-factor-bound ribosomes captured before peptide release showed that the GGQ loop promotes a *C3*′*-endo* pucker of the terminal adenosine, positioning its 2′-OH to attack the ester carbonyl^8^. Our paused ribosome adopts the same ribose pucker without a release factor, but the ester linkage has a different orientation. U_2585_ holds the peptidyl-tRNA with its ester linked carbonyl oxygen directed towards C_2063_ of the base triple, leaving the nearby 2′-OH unfavorably aligned for nucleophilic attack (**Fig. 5B, Extended Data Fig. 18B**). Thus, this proximity alone does not establish a reactive geometry. In addition, structures with an accommodated aminoacyl-tRNA or a release factor show U_2585_ repositioned and the ester carbonyl directed away from C_2063_^8,46^ (**Extended Data Fig. 18**), which supports a model in which A-site occupancy reorganizes the peptidyl-tRNA for catalysis.

By resolving hydrogen positions and protonation states in the PTC, this structure suggests an extension of the induced-fit model ^9^ and explains how the protonated base triple and U_2585_ stabilize a peptidyl-tRNA conformation that disfavors premature hydrolysis. Accommodation of the aminoacyl-tRNA is coupled with reorientation of A_76_ of the peptidyl-tRNA and surrounding nucleobases to permit peptide-bond formation, whereas recruitment of a release factor and insertion of its GGQ loop into the A-site promote hydrolysis of the peptidyl-tRNA ester bond (**Fig. 5C**).

## DISCUSSION

To date, biomolecular structures have mostly been defined by heavy-atom positions, leaving hydrogens largely unassigned. Yet these missing atoms are central to the formation of hydrogen-bond networks that support proton-transfer reactions in many biological systems. Here, we determined the first atomic resolution (1.3 Å) structure of a bacterial ribosome paused at a defined site during translation. The structure allowed us to confidently locate more than 40,000 hydrogens, some of which are associated with uncommon amino acid and nucleobase charged states. Moreover, our analysis identified a previously unobserved conformation of the peptidyl-tRNA in the PTC of the paused ribosome.

Reaching atomic resolution required both isolation of a homogeneous translating ribosomal complex and optimization of our cryo-EM image acquisition pipelines. Improvements in cryo-EM data collection and image processing, together with atomic model refinement and the calculation of hydrogen-omit *Fo–Fc* difference maps using *Servalcat*^47^, enabled clear visualization of hydrogen atom densities in the ribosome core.

In this ultra-high-resolution structure of the ribosome, we identified the two neutral histidine tautomers along with their charged imidazolium form, all three displaying different hydrogen-bonding potential. For instance, local hydrogen bonds stabilize the tautomer required for efficient phosphorylation in the CheA kinase^48^. Beyond catalysis, analysis of amyloid-β suggests that histidine tautomeric states can influence peptide conformation^49^. In our structure, resolving these three states clarifies the hydrogen-bonding patterns they form with surrounding rRNA and r-protein residues.

In rRNA, rarely documented nucleobase protonation states were observed to expand the base-pairing repertoire. For instance, protonated C^+^_2575_ and anionic G^-^_741_ support non-canonical pairs with unique geometries that cannot be explained by their neutral forms^19,20^. In the PTC, the protonated A_2450_ allows the formation of the A^+^_2450_•C_2063_ wobble pair within a conserved base triple that helps position the CCA end of the P-site tRNA. Resolving this specific A^+^_2450_ hydrogen position provides direct support for a long-proposed interaction^10,11^ and connects its fine-tuned chemistry to peptidyl-tRNA positioning and to pK_a_ sensitivity. Because this pair is conserved across all domains of life, mechanistic models of peptide-bond formation and peptidyl-tRNA hydrolysis should include a protonated A^+^_2450_, in bacterial as well as in eukaryotic ribosomes. In the decoding center, an A^+^_1500_•m^4^Cm_1402_ wobble pair is characterized here for the first time. Its structural similarity to the A^+^•C pair in the PTC reveals a possible shared protonation-dependent interaction at the ribosome’s two key and most ancient functional centers.

Further, this canonical elongation intermediate allowed us to examine the placement of the CCA tail of the P-site tRNA while awaiting the arrival of the next aminoacyl-tRNA. Our complex contains peptidyl-tRNA in the classical P/P configuration, a state also observed among the translation states resolved *in situ* in bacterial and human cells^50,51^. Capturing this short-lived state allowed us to resolve the ribose pucker and ester geometry at the end of the peptidyl-tRNA. Comparison with pre-attack and release-factor-bound complexes^8,46^ suggests that the protonated base triple and U_2585_ help maintain a geometry unfavorable for hydrolysis while the A-site is vacant. Although the terminal adenosine’s 2′-OH remains near the ester carbonyl, their relative orientation disfavors nucleophilic attack. These comparisons support a ‘gating’ model (**Fig. 5C**) in which aminoacyl-tRNA accommodation or release-factor binding reorganizes the PTC and the P-site tRNA for peptide bond formation or peptide release.

In addition to the protonated A^+^_2450_ observed here, early chemical probing suggested a near-neutral pK_a_ for the neighboring PTC residue A_2451_, leading to proposed models in which it acts as a general acid–base catalyst during peptide bond formation^3^. However, subsequent work showed that pH-dependent conformational changes could account for its altered pK_a_, suggesting that A_2451_ protonation is a feature of inactive ribosomes^4,6^. Unlike A^+^_2450_, A_2451_ shows no evidence of N1 protonation in our structure, consistent with our ribosome complexes representing active translation intermediates. Together, these observations illustrate how high-resolution ribosome structures can directly reveal the protonation states of rRNA nucleotides that are relevant to ribosome function. Extending these observations to other translation states will help clarify how hydrogen bonding and protonation contribute to substrate selection and catalysis.

The hydrogen positions and protonation states resolved in this study provide an experimental reference and a resource structure for developing and testing computational models of RNA and RNA–protein interactions, including AI-based approaches^52^. At the catalytic center of the ribosome, these assignments will inform atomistic simulations of substrate and drug interactions^53^ and will ultimately help guide efforts to design ribosome-targeting molecules and engineer ribosome function^54–56^.

## METHODS

### Ribosome-nascent chain (RNC) purification

The T4 phage *gene 60* bypassing cassette was synthesized as a gBlock (IDT). The construct contained a T7 promoter and Shine–Dalgarno sequence upstream of a 3×FLAG tag, followed by a TEV protease cleavage site and the bypass sequence of T4 gene *60* (**Extended Data Fig.1**). The DNA template was PCR-amplified and transcribed *in vitro* using the T7 RiboMAX express large scale RNA production system (Promega). The resulting RNA was purified by lithium chloride precipitation.

We used gene *60* translational bypassing to generate ribosomes that resume canonical elongation at a downstream Gly landing codon^33,34^. *In vitro* translation reactions were performed using a custom PUREfrex 2.0 system lacking RF1 (GeneFrontier). Reactions contained 200 ng of mRNA per μL in a total volume of 1 mL, incubated at 20 °C for 20 min and were then shifted to 30 °C for 4 min to promote bypassing^33^. Two Trp codons were introduced immediately downstream of the Gly landing codon, and Trp was omitted from the translation reaction to trap ribosomes after successful bypassing. Translation mixtures were cooled on ice for 10 min, and HEPES-KOH (pH 7.5) was added to a final concentration of 50 mM. Samples were directly incubated with anti-FLAG M2 affinity beads (Sigma) for 1.5 h at 4 °C with rocking. Beads were sequentially washed with RNC buffer (50 mM HEPES, pH 7.5, 100 mM KOAc, 6 mM Mg(OAc)_2_, 1 mM DTT), wash buffer 1 (RNC buffer + 0.1% Triton X-100), and wash buffer 2 (50 mM HEPES, pH 7.5, 250 mM KOAc, 6 mM Mg(OAc)_2_, 1 mM DTT, 0.5% Triton X-100). Bound ribosomes were eluted by treatment with 35 units of TEV protease (Promega) in RNC buffer overnight at 4 °C with rocking to exclude ribosomes that may have paused earlier than the Trp site. The eluted ribosomes were centrifuged at 100,000 rpm for 1 h at 4 °C in a TLA-120.2 rotor (Beckman Coulter). The supernatant was discarded, and the ribosome pellet was resuspended in RNC buffer at ∼100 nM.

### Western blot

Samples were denatured in 1x Laemmli buffer for 5 minutes at 98°C and separated on NuPAGE 4 to 12% Bis-Tris gels (Invitrogen). Proteins were transferred onto Amersham Protran 0.2 μm nitrocellulose membranes (GE Healthcare Life Sciences) and blocked for 1 hr in 5% skim milk in PBS-T. Membranes were incubated at 4°C overnight with primary anti-FLAG antibody (Sigma, F1804) and for 1 hr with appropriate fluorescently labelled secondary antibodies. Blots were imaged using a LI-COR Odyssey Infrared Imaging Scanner.

### Cryo-EM sample preparation and data collection

Quantifoil Cu200 R2/1 grids coated with a 2-nm carbon film were glow-discharged for 15 s in a Fischione 1070 plasma cleaner using a 90:10 Ar/O gas mixture. 2.5µL of purified ribosome sample (∼100 nM) was then applied to each grid. Grids were equilibrated for 30 s at 6 °C and 100% relative humidity in a Vitrobot Mark IV (Thermo Fisher Scientific), blotted for 2 s using a blot force of -6 or 0, and immediately vitrified by plunging into liquid ethane.

Two cryo-EM datasets were acquired using the Titan Krios G4 microscope (Thermo Fisher Scientific) operated at 300 kV equipped with a C-FEG, Falcon 4i direct electron detector and Selectris X Energy Filter. The first dataset was collected at nominal magnification of 165kx, corresponding to a physical pixel size of 0.731 Å, with C2 and objective apertures set to 50 µm and 100 µm, respectively. Data were collected using spot size 5, a 460 nm beam diameter, with 16 exposures per hole, a cumulative dose of ∼40 e /Å² and saved in EER file format. For the second dataset, the objective aperture was omitted and data were collected at a nominal magnification of 215kx, corresponding to a physical pixel size of 0.572 Å. Data were collected using spot size 5, a 420 nm beam diameter, and 20 exposures per hole with a total dose of ∼40 e /Å². For both datasets, the energy-filter slit width was set to 10 eV, and the target defocus range was -0.5 to -1.5 µm with 0.1 µm steps. A total of 31,664 and 53,013 movies were collected for dataset 1 and dataset 2, respectively.

### Single particle cryo-EM analysis

#### Dataset 1

All cryo-EM data were processed in CryoSPARC v4.6^57^. A total of 31,664 movies were initially imported and processed without upsampling. Motion correction with dose weighting and contrast transfer function (CTF) estimation were performed in CryoSPARC. Particles were selected by template picking using a particle diameter of 250 Å and extracted into a 512 x 512 pixel box size. A total of 2,719,469 particles were extracted for 2D classification, and approximately 2.4 million particles were selected and subjected to heterogeneous refinement to remove non-ribosomal particles. Homogeneous refinement of the final ∼1.9 million ribosome particles yielded a consensus reconstruction at 1.48 Å resolution, as determined by the gold-standard Fourier shell correlation (GSFSC) criterion at 0.143.

For super-resolution processing of dataset 1, the original EER movies were re-imported into CryoSPARC with an EER upsampling factor of 2, corresponding to a twofold increase in linear sampling and an effective pixel size half that of the native sampling. Blob picker was used to pick ribosome particles with a minimum and maximum diameter of 150 Å and 300 Å, respectively. A total of 2,785,578 particles were extracted for 2D classification and Fourier cropped to accelerate data processing. Following heterogenous refinement to remove poorly aligning non-ribosomal particles, the ribosomal particles were reextracted at a 750 x 750 pixel box size, refined, and subjected to reference-based motion correction. Non-uniform refinement was performed using an initial low-pass resolution of 5 Å, with per-particle defocus optimization, per-group CTF optimization, and Ewald sphere correction enabled. This yielded a final consensus reconstruction at 1.37 Å resolution as determined by the GSFSC between independently refined half-maps at the 0.143 criterion. Local resolution was estimated using the same GSFSC cutoff of 0.143.

#### Dataset 2

A total of 53,013 movies were collected at a nominal magnification of 215,000× and imported into CryoSPARC without upsampling, corresponding to a physical pixel size of 0.572 Å. Data were processed using a similar workflow. Movies were motion-corrected and dose-weighted, followed by contrast transfer function (CTF) estimation. Particles were selected by blob picking using minimum and maximum diameters of 250 and 400 Å, respectively, and extracted into a 640 x 640 pixel box and Fourier cropped to 128 × 128 pixels to accelerate particle classification. A total of 2,733,296 particles were extracted. Following 2D classification, ribosome particles were subjected to heterogeneous refinement to remove residual non-ribosomal particles. The remaining particles were re-extracted into 640 × 640-pixel boxes and subjected to homogeneous refinement, followed by reference-based motion correction in CryoSPARC.

The final set of 2,148,451 particles was subjected to non-uniform refinement using an initial low-pass resolution of 5 Å, with per-particle defocus optimization, per-group CTF optimization and Ewald sphere correction enabled. The resulting consensus 70S reconstruction reached an overall resolution of 1.30 Å, as determined by the GSFSC between independently refined half-maps at the 0.143 criterion. Signal subtraction was subsequently performed for the 50S and 30S subunits, followed by independent focused refinement of each subunit to improve local map quality and resolution. Local resolution was estimated in CryoSPARC at an FSC cutoff of 0.143.

### Model refinement in *Coot* and *Phenix*

The *E. coli* 70S ribosome structure from PDB 8B0X^16^, obtained from strain MRE600, was used as the initial model and rigid-body fitted into the cryo-EM map using *ChimeraX*^58^. rRNA sequences and residue numbering were adjusted to match the 23S, 16S, and 5S rRNAs of *E. coli* K-12 substrain MG1655 whose numbering slightly differs from that of MRE600. The P-site tRNA was modeled as tRNA^Gly^ based on the observed anticodon nucleobase densities (**Extended Data Fig.4**). Small ribosomal proteins were initially adjusted as rigid bodies in *Coot* v0.9.6, followed by manual rebuilding of rRNA and protein side chains. Mg^2+^ and K^+^ assignments were adjusted and validated using *Cat_Wiz*^32^ leading to only a few modifications compared with 9Q87, the optimized version of 8B0X. Water molecules were manually placed following inspection of the map. All known *E. coli* rRNA, r-protein and tRNA^Gly^ modified residues were modeled, including the 5-hydroxycytidine (TKW_a:2501_) in the PTC and the 5-methylaminomethyluridine at the anticodon wobble position. Additionally, three anionic uridines (WWU_A:677_, WWU_A:1086_, WWU_a:2312_), one anionic guanine^20^ (WWG_A:741_), three protonated cytosines^19^ (CH_a:475_, CH_a:1320_, CH_a:2575_) and two protonated adenines (AP7_A:1500_, AP7_a:2450_) were added to the model (**Fig. 4**). The UWW, WWU and WWG are temporary residue names before assignment/approval by the PDB.

The 50S and 30S models were refined in real space using *Phenix* v1.21.2^59^ with five refinement macrocycles using Ramachandran and side-chain rotamer restraints. Secondary-structure restraints were disabled to permit refinement against the high-resolution experimental density maps. Identified geometric outliers and other modeling issues were corrected through iterative rounds of local refinement in *Coot* ^60^. Map smoothing in *Coot* was used for visualization. Structural analysis and figure preparation were performed with *Coot* v1.3.1 and ChimeraX. Relevant data are summarized in **Table S1**. Sharpened maps (dataset 2) are used to visualize the small subunit rRNA, large subunit rRNA, and tRNA with B-factors of -30.8, -20, -5 Å², respectively.

### *Servalcat* refinements for calculating hydrogen-omit difference maps

The *Servalcat 0.4.147* package was used to generate normalized hydrogen-omit *Fo-Fc* maps based on electron scattering factor tables and unsharpened half-maps^47^. Anisotropic B-factors were estimated through 10 steps of fixed-coordinate refinement with the *“refine_spa_norefmac”* module. Next, the hydrogen-omit *Fo-Fc* maps were calculated by using the *Servalcat “fofc”* module and hydrogen-free model structures.

To remove a few spurious densities in the *Fo-Fc* maps that result from documented approximations in the atomic scattering factor tables^61^ and that are observed, among others, around phosphorus atoms and purine C4/C5 atoms (**Extended Data Fig.7**), negative map densities were masked. Further, a 1.3 Å radius mask was applied around a selection of heavy atoms not covalently attached to hydrogens. The resulting maps, called *Fo-Fc_m_* maps (“m” standing for masked), were used for visualization.

Then, hydrogen atoms were added to the models using the *Servalcat “h_add”* module with the *“--pos nucl”* option which places hydrogens at their estimated nuclear positions, as required for cryo-EM structures. Special care was taken to adjust the stereochemistry of the added hydrogens according to IUPAC rules ^62^. Planarity of the NH and NH_2_ groups of rRNA and r-protein residues was checked and enforced when needed. To reduce the number of false positives, we only placed hydrogens on heavy atoms with B-factors below 40 Å^2^ and when the densities in the *Fo-Fc* maps at the estimated hydrogen position were above 1.0 in the difference maps. For some –NH and –CH groups, density was visible for only one of the two hydrogens, whereas the other showed little or no density. For visualization purposes, we kept both hydrogens in the final models, with the occupancy factor of the weaker ones set to zero. The origin of this behavior is not clearly understood. However, it can be hypothesized that some hydrogens are more sensitive to radiation damage than others.

The procedures used to assign the His orientations and protonation states as well as the orientations of the Asn/Gln amide groups, and the orientation of the mobile hydroxyl/thiol and methyl/ammonium groups are described below.

First, our procedure placed four hydrogens on the histidine rings. The HD2/HE1 carbon-bound hydrogens served as an internal reference. Since they are non-exchangeable, they can be used to precisely orient the rings. In many instances, hydrogen densities unambiguously define the histidine protonation states (**Fig. 3**). When the N-bound HD1/HE2 hydrogens showed weak or no density, the orientation was estimated based on the presence of N-H hydrogen bonds with neighboring atoms. When no hydrogen bonds could be inferred, the orientation was considered “undefined” and two alternate conformations with 50% occupancy each were overlaid (**Table S3**).

The orientation of the Asn/Gln amide groups was established based on the presence of two *Fo-Fc* density spots attributable to the NH_2_ hydrogens. When no density spots were seen, the NH_2_ hydrogens were removed. For the latter residues, as for histidines, the side chain orientation was chosen to satisfy potential hydrogen bonds with neighboring residues. When these two steps were inconclusive, the amide O/N atoms were modeled as two alternate conformations with a 50% occupancy each.

All mobile hydrogens belonging to hydroxyl/thiol and methyl/ammonium groups were removed since we found that the *Servalcat “h_add”* module did not systematically place these atoms into the appropriate *Fo-Fc* densities. Given its lower resolution, they were also not assigned in the 30S. However, in the 50S, they were repositioned with our own procedure, as follows. For methyl/ammonium groups, the hydrogens were reoriented against the *Fo-Fc* maps through a search in discrete rotation steps that optimized the density map values at the three hydrogen positions. If at least two hydrogens showed density values below 1.0, all three hydrogens were removed. If only one hydrogen showed a density below 1.0, this atom was kept in the final model with an occupancy set to zero.

Hydroxyl/thiol groups were then reoriented to maximize density. However, when the O/S atoms were already involved in a hydrogen bond with an NH/NH_2_ group, the next best orientation was chosen. In the case of hydroxyl zippers, i.e., hydrogen bonds between two hydroxyl groups (**Extended Data Fig.11B**), when the two hydroxyl hydrogens were closer than 2.0 Å, the hydrogen with the higher density was kept and the other was reoriented. If the new position resulted in a density value below 1.0, then the corresponding hydrogen was removed. Overall, the observed 2’OH orientations correlate well with those derived from a previous molecular dynamics simulation. A summary is provided in **Table S4**.

## Acknowledgements

We thank Pramod R. Bhatt for guidance to K. M. O. on construct design and ribosome preparation. We thank Michael Purdy (UVA molecular electron microscopy core) for computation support. We thank Simon Fromm from the EMBL Imaging Centre for the discussion and support with data acquisition. We thank Abhay Kotecha and Fujiet A. Koh for advice on super-resolution processing. We thank Keitaro Yamashita for technical guidance with Servalcat refinements. We are grateful to all members of the Jomaa, Atkins, and Mattei labs for helpful discussion, and to Eric Westhof for advice. Schematics were created in BioRender by EM, https://BioRender.com/2pd6m4i. We acknowledge the access and services provided by the Imaging Centre at the European Molecular Biology Laboratory (EMBL IC), generously supported by the Boehringer Ingelheim Foundation.

## Author contributions

A.J., E.M., P.A., J.F.A., and S.M. conceived this study. K.M.O. purified the ribosomes. Z.Y. prepared grids and collected the EM data. E.M. processed the cryo-EM data. E.M. and P.A. built the atomic model of the ribosome. P.A. conducted refinements in Servalcat to generate difference maps. E.M. and P.A. analyzed the structures. E.M., A.J., and P.A. wrote the initial draft of the manuscript. A.J., E.M., P.A., S.M., J.F.A., and Z.Y. edited the manuscript. All authors contributed to the final version of the manuscript.

## Data and materials availability

The cryo-EM maps have been deposited in the Electron Microscopy Data Bank (EMDB) with accession codes EMD-XXXXX (Dataset 1 super-resolution consensus), EMD-XXXXX (Dataset 2, consensus), EMD-XXXXX (Dataset 2, 50S) and EMD-XXXXX (Dataset 2, 30S). The corresponding atomic coordinates including hydrogens have been deposited in the Protein Data Bank (PDB) under accession codes XXXX and XXXX for the 50S and 30S subunits, respectively. The *Fo-Fc* and *Fo-Fc_m_* maps are available from the authors upon request. All other data are available in the main text or the supplementary materials.

