## Extended Data for "Hydrogen chemistry of the translating ribosome revealed at 1.3 Å"


*Maldosevic E. et al.*

Corresponding authors: p.auffinger@unistra.fr and ahmadjomaa@virginia.edu


### Extended data contents:


**Extended Data Fig. 1.** A TEV cleavage site serves as a molecular tape measure for elution of paused ribosomes.

**Extended Data Fig. 2.** Super-resolution processing of single particle cryo-EM data led to a global 1.37 Å structure of the translating ribosome.

**Extended Data Fig. 3.** Cryo-EM data collection at smaller pixel size and with the objective aperture retracted enables a 1.30 Å reconstruction of the translating ribosome.

**Extended Data Fig. 4.** Ribosomes paused with $tRNA^{Gly}$ in the P-site.

**Extended Data Fig. 5.** Nascent chain density in the polypeptide exit-tunnel.

**Extended Data Fig. 6.** Density separation of individual atoms observed for natural and modified amino acids within the high-resolution core of the large subunit.

**Extended Data Fig. 7.** Mask-normalized difference maps enable direct visualization and analysis of hydrogens.

**Extended Data Fig. 8.** $Fo\text{-}Fc_m$ difference maps allow hydrogen atom visualization belonging to rRNA bases and amino acid side chains.

**Extended Data Fig. 9.** Hydrogens on modified rRNA residues.

**Extended Data Fig. 10.** Hydrogens involved in r-protein secondary structures.

**Extended Data Fig. 11.** Hydrogen bonding in rRNA secondary and tertiary structures.

**Extended Data Fig. 12.** $Fo\text{-}Fc_m$ difference maps reveal alternate amino acid and rRNA conformations.

**Extended Data Fig. 13.** $Fo\text{-}Fc_m$ difference maps reveal discrete conformational changes within a stack of RNA bases.

**Extended Data Fig. 14.** Hydrogen densities observed in the small subunit.

**Extended Data Fig. 15.** Structural conservation from bacteria to humans of the PTC $A^+$•C wobble base-pair and associated base triple.

**Extended Data Fig. 16.** Doxycycline binding in the exit tunnel disrupts the conserved PTC $A^+$•C pair.

**Extended Data Fig. 17.** Comparison of the PTC base triple with misfolded PTC structures from *E. coli* Δ9/10 strains.

**Extended Data Fig. 18.** The P-tRNA adopts a distinct conformation compared to pre-attack states.

---

**Table S1.** Cryo-EM data collection, refinement and validation statistics.

**Table S2.** Hydrogen count in the 30S and 50S subunits.

**Table S3.** Count of His/Asn/Gln ring and amide groups.

**Table S4.** Count of hydrogens belonging to mobile hydroxyl/thiol and methyl/ammonium groups.

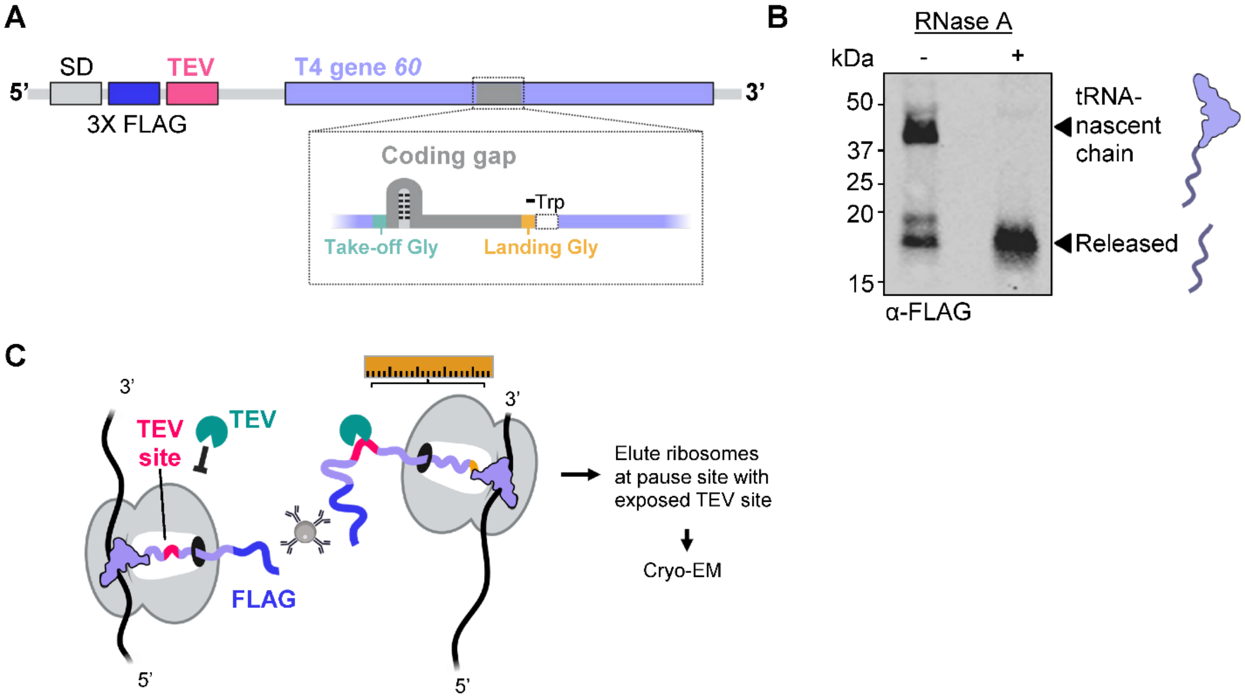


**Extended Data Fig. 1. A TEV cleavage site serves as a molecular tape measure for elution of paused ribosomes.** **(A)** Schematic of the construct used to pause ribosomes translating T4 phage gene *60*. Inset shows a schematic of the bypassed untranslated coding gap between the take-off Gly codon to the landing Gly codon. To stall ribosomes after the landing site, Trp codons were introduced downstream of the landing site, and *in vitro* translation was performed in the absence of Trp. **(B)** *In vitro* translation of the construct shown in (A) produces a major higher-molecular-weight species corresponding to the peptidyl-tRNA. RNase A treatment shifts this species toward the expected molecular weight of the released peptide. **(C)** Schematic depiction of the cryo-EM sample preparation approach.

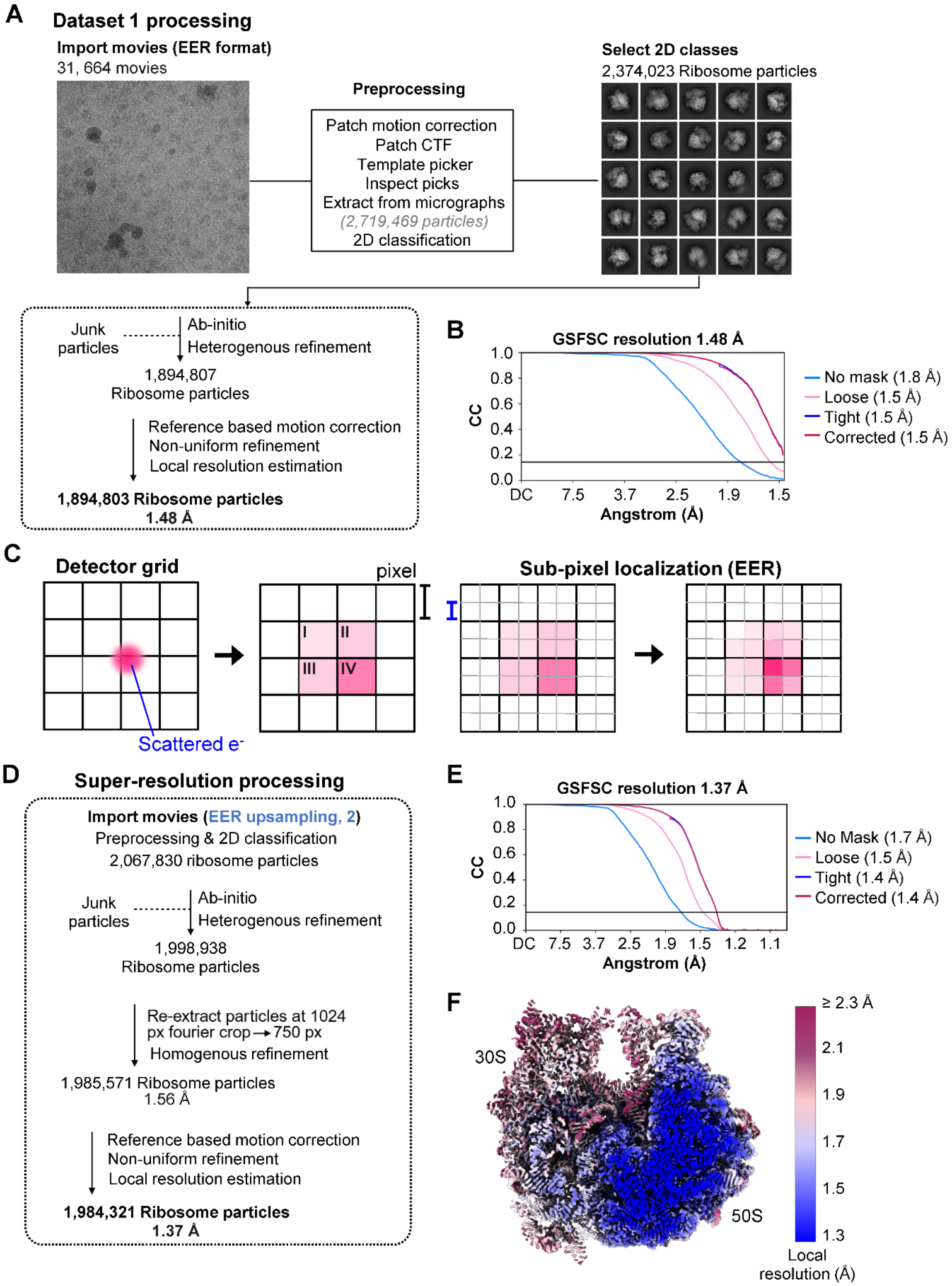



**Extended Data Fig. 2. Super-resolution processing of single particle cryo-EM data led to a global 1.37 Å structure of the translating ribosome. (A)** Preprocessing workflow for the initial dataset. Movies were motion corrected, followed by CTF estimation in *cryoSPARC*. Ribosome particles were identified by blob and template picking using a particle diameter of 250 Å. Particles were extracted in 512 × 512-pixel boxes and subjected to 2D classification. A representative micrograph and selected 2D class averages are shown. Particles assigned to well-defined ribosome classes were selected, and a subset was used for *ab initio* reconstruction to generate initial 3D volumes for subsequent heterogeneous refinement. Heterogeneous refinement was conducted to remove poorly aligned and non-ribosomal particles. In total, approximately 1.9 million ribosome particles contributed to the final reconstruction. **(B)** Gold-standard Fourier shell correlation (GSFSC) curve for the initial reconstruction, showing that the FSC remained above the 0.143 criterion at the Nyquist frequency, indicating that the attainable resolution was limited by the sampling of the dataset. **(C)** Schematic showing assignment of electron events in counting and super-resolution processing, in which upsampling of data recorded in electron-event representation (EER) format enables recovery of spatial-frequency information beyond the conventional physical-pixel Nyquist limit. **(D)** Reprocessing workflow following EER upsampling in *cryoSPARC* using the same general approach as in (A). Approximately 2 million ribosome particles contributed to a final reconstruction with a global resolution of 1.37 Å as determined by GSFSC. **(E)** GSFSC curve for the final bacterial ribosome reconstruction following super-resolution processing. **(F)** Cryo-EM density map of the bacterial ribosome colored by local resolution estimated in *cryoSPARC* using an FSC cutoff of 0.143.

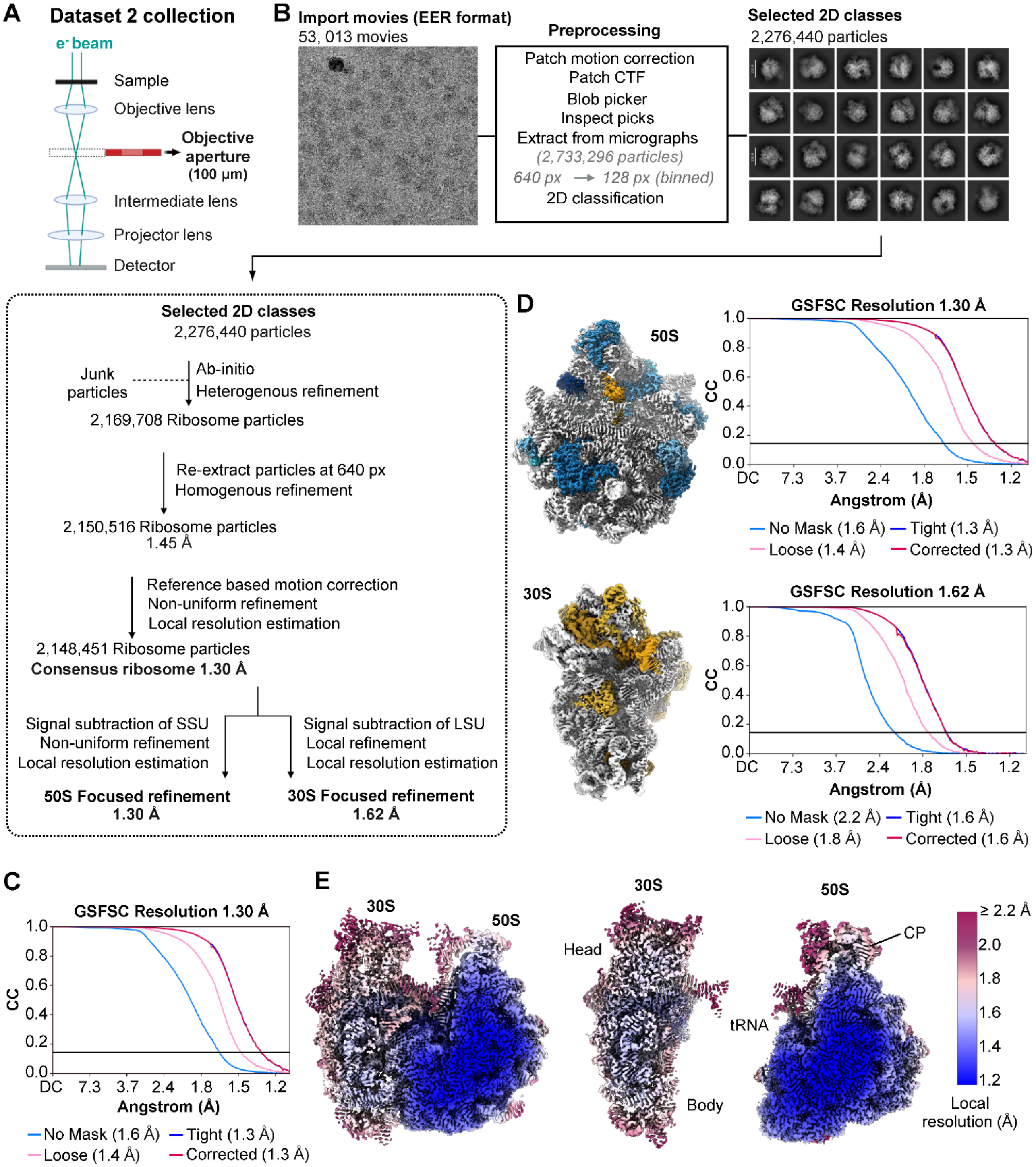


**Extended Data Fig. 3. Cryo-EM data collection at smaller pixel size and with the objective aperture retracted enables a 1.30 Å reconstruction of the translating ribosome. (A)** Schematic of an abbreviated electron-optical column, from the specimen to the detector, depicting the retraction of the 100 μm objective aperture prior to data collection. **(B)** Preprocessing workflow for dataset 2, collected from the same ribosome sample as in **Extended Data Fig. 2**. Movies were motion corrected, followed by CTF estimation in cryoSPARC. Ribosome particles picked with blob picker using minimum and maximum particle diameters of 250 Å and 400 Å, respectively. Particles were extracted in 640 × 640-pixel boxes and Fourier cropped to 128 × 128 pixels to accelerate classification. A representative micrograph and selected 2D class averages are shown. Particles assigned to well-defined ribosome classes were selected and a subset was used for *ab initio* reconstruction to generate initial 3D volumes for subsequent heterogeneous refinement. Heterogeneous refinement was used to remove poorly aligned and non-ribosomal particles. In total, approximately 2.1 million ribosome particles contributed to a final reconstruction with a global resolution of 1.30 Å, as determined by the GSFSC at the 0.143 cut-off. Signal subtraction and focused refinement of the large and small subunits yielded resolutions of 1.30 Å and 1.62 Å, respectively. **(C)** GSFSC curve for the consensus ribosome reconstruction. **(D)** GSFSC curves for the focused refinements of the large (top) and small (bottom) ribosomal subunits. **(E)** Cryo-EM density maps of the consensus ribosome and the 30S and 50S subunits colored by local resolution estimates at an FSC cutoff of 0.143.

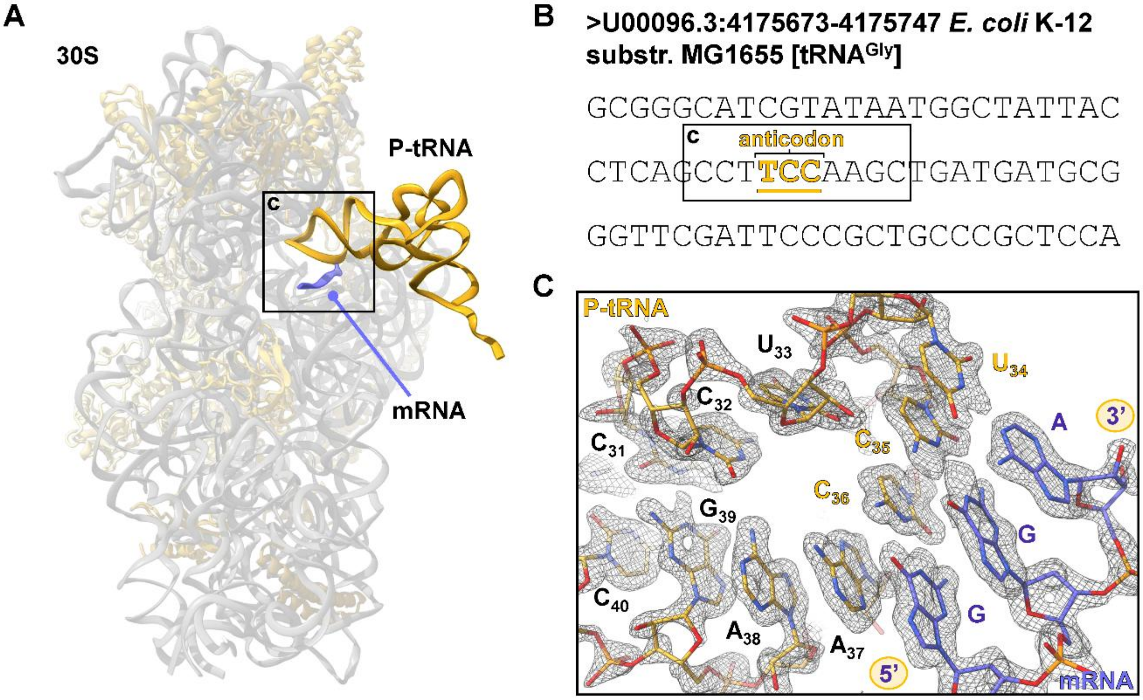



**Extended Data Fig. 4. Ribosomes paused with $tRNA^{Gly}$ in the P-site. (A)** Overview of the focused 30S model highlighting the mRNA and P-site tRNA. **(B)** Sequence of the *E. coli* K-12 strain $tRNA^{Gly}$ used to model the tRNA. **(C)** Closeup of the anticodon loop of the P-site tRNA highlighting the codon-anticodon base pairing in the sharpened 30S cryo-EM map.

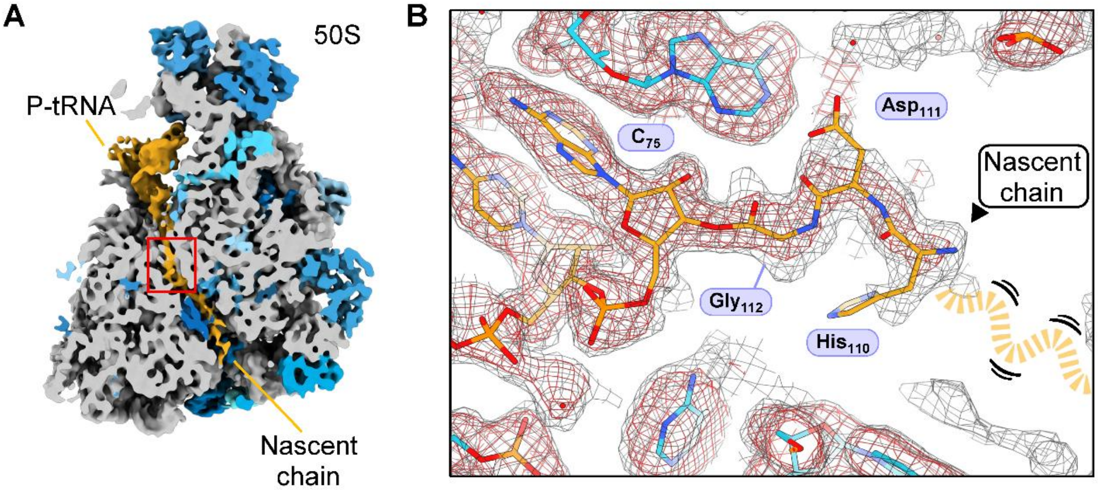


**Extended Data Fig. 5. Nascent chain density in the polypeptide exit-tunnel. (A)** The red box shows the nascent chain density observed in the large subunit in a 5 Å low pass filtered map. **(B)** Fit of the C-terminal amino acids and tRNA CCA end in a 2 Å low pass filtered map shown at different thresholds.

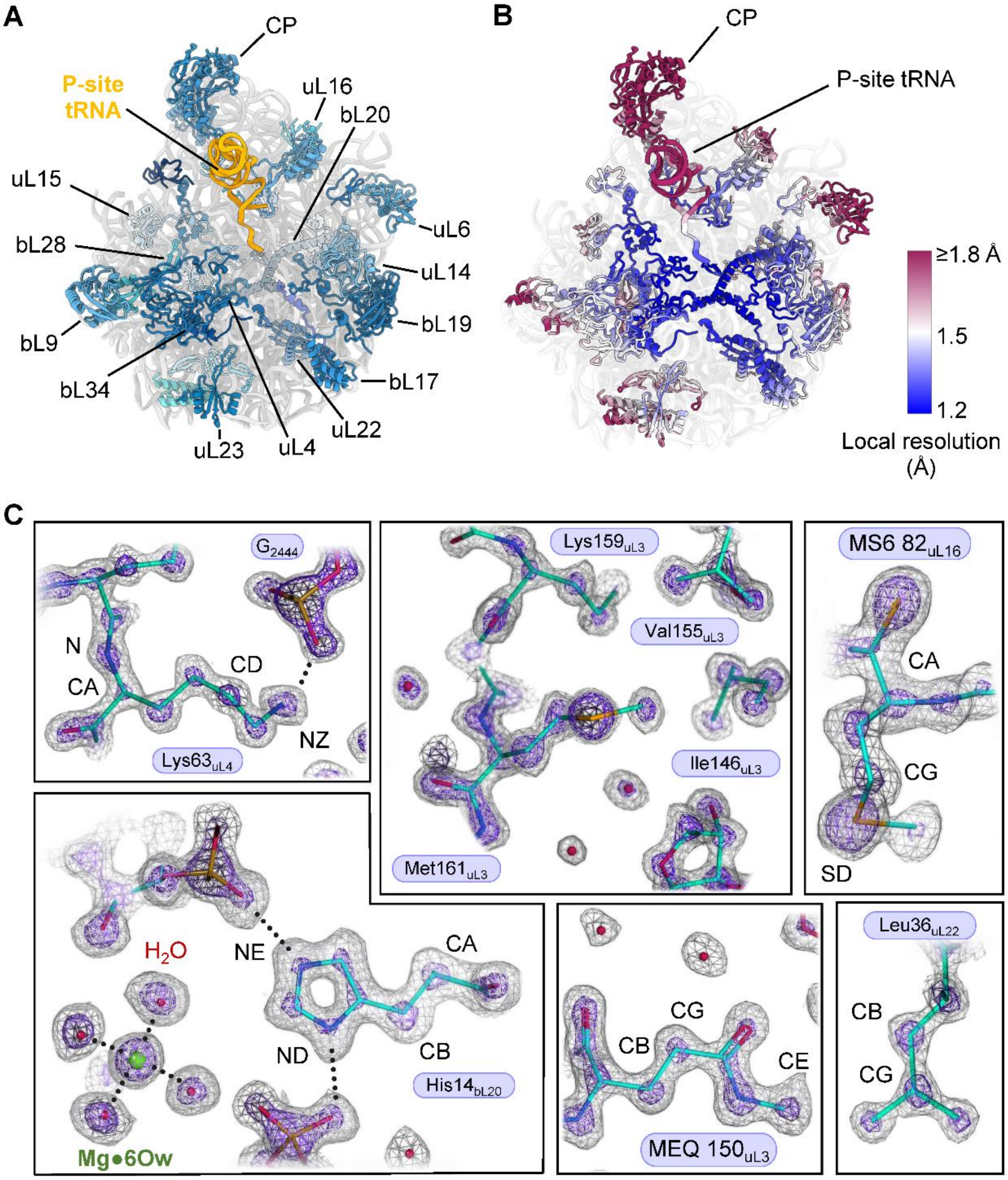



**Extended Data Fig. 6. Density separation of individual atoms observed for natural and modified amino acids within the high-resolution core of the large subunit. (A)** Model of the 50S subunit highlighting ribosomal protein extensions that project into the core of the large subunit. The rRNA is shown as a transparent gray model. CP: central protuberance. **(B)** Model of the 50S ribosomal proteins and P-site tRNA colored according to local resolution. **(C)** Examples of individual atom density separation observed for natural and modified “MEQ: N5-methylglutamine”; “MS6: (2S)-2-amino-4-[methylsulfanyl]butane-1-thiol” amino acid side chains within the highest-resolution regions of the large subunit. Sharpened maps are shown at high (purple) and low (transparent grey) thresholds.

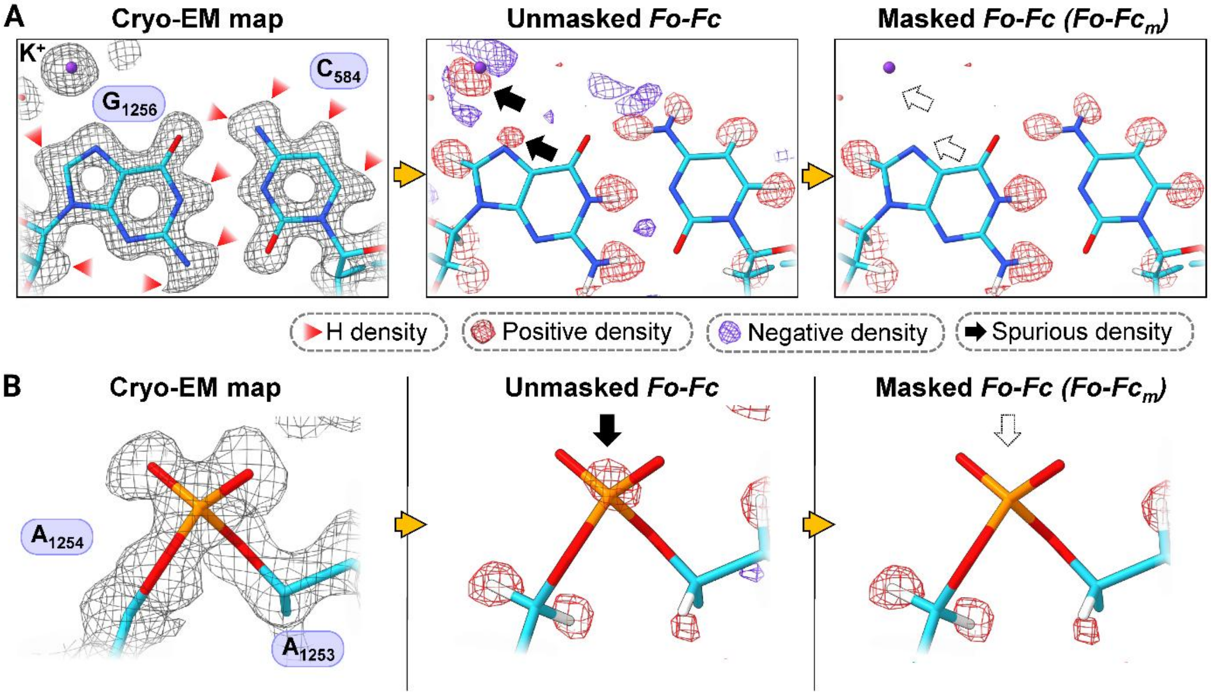


**Extended Data Fig. 7. Mask-normalized difference maps enable direct visualization and analysis of hydrogens. (A)** Cryo-EM density of a G=C cWW pair showing bumps attributed to hydrogen atom densities (red arrowheads). The unmasked difference map contains additional positive/negative densities surrounding heavy atoms, which were masked to facilitate visualization of the hydrogen atom densities. **(B)** Masking approach as applied to the phosphate backbone between $A_{1253}$ and $A_{1254}$ to remove spurious positive densities. Sharpened cryo-EM maps were used for visualization.

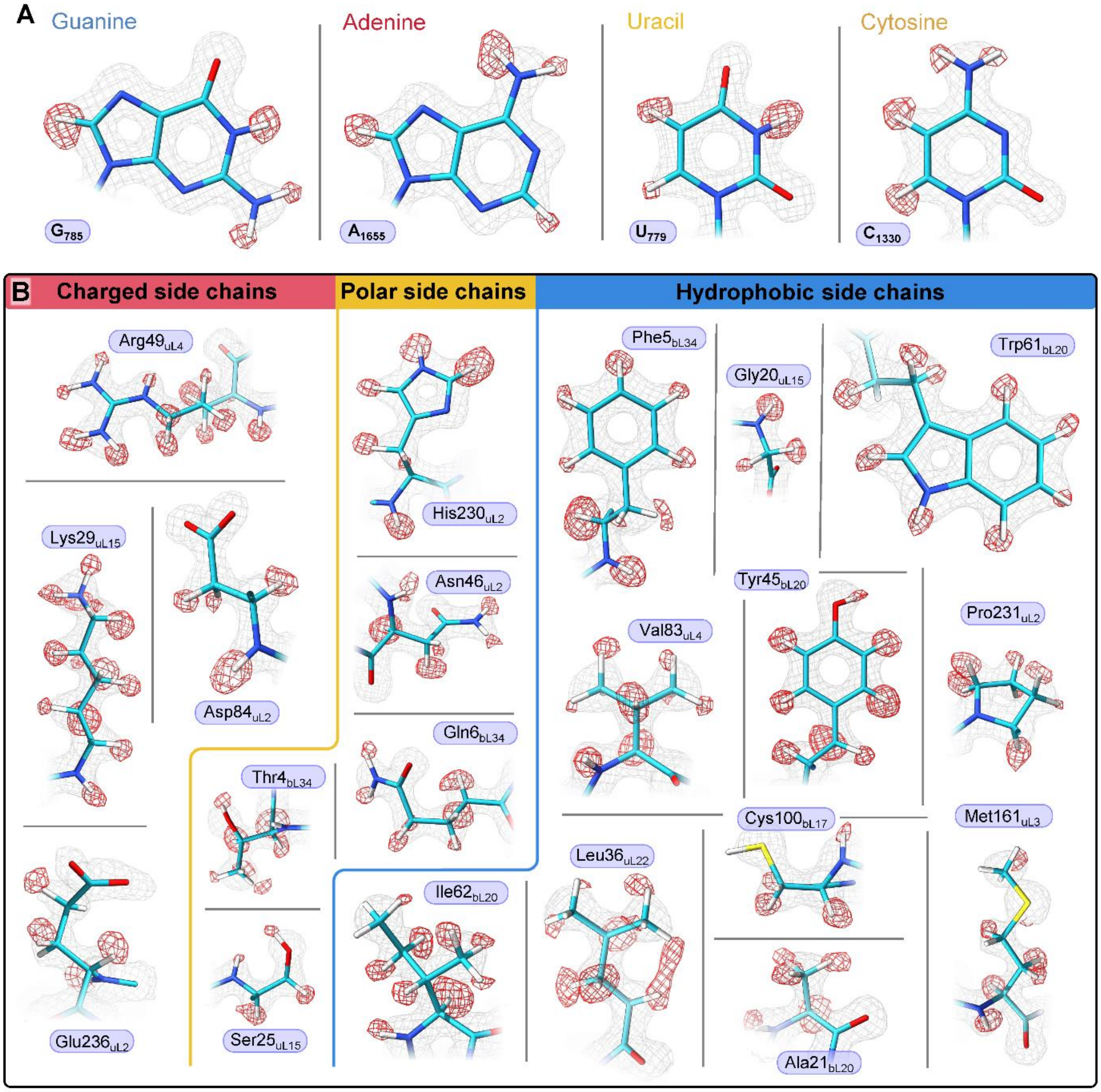


**Extended Data Fig. 8. $Fo\text{-}Fc_m$ difference maps allow hydrogen atom visualization belonging to rRNA bases and amino acid side chains. (A)** Isolated hydrogen densities corresponding to guanine, adenine, uracil, and cytosine nucleobases. **(B)** Hydrogen densities observed for charged, polar, and hydrophobic amino acid side chains within r-proteins.

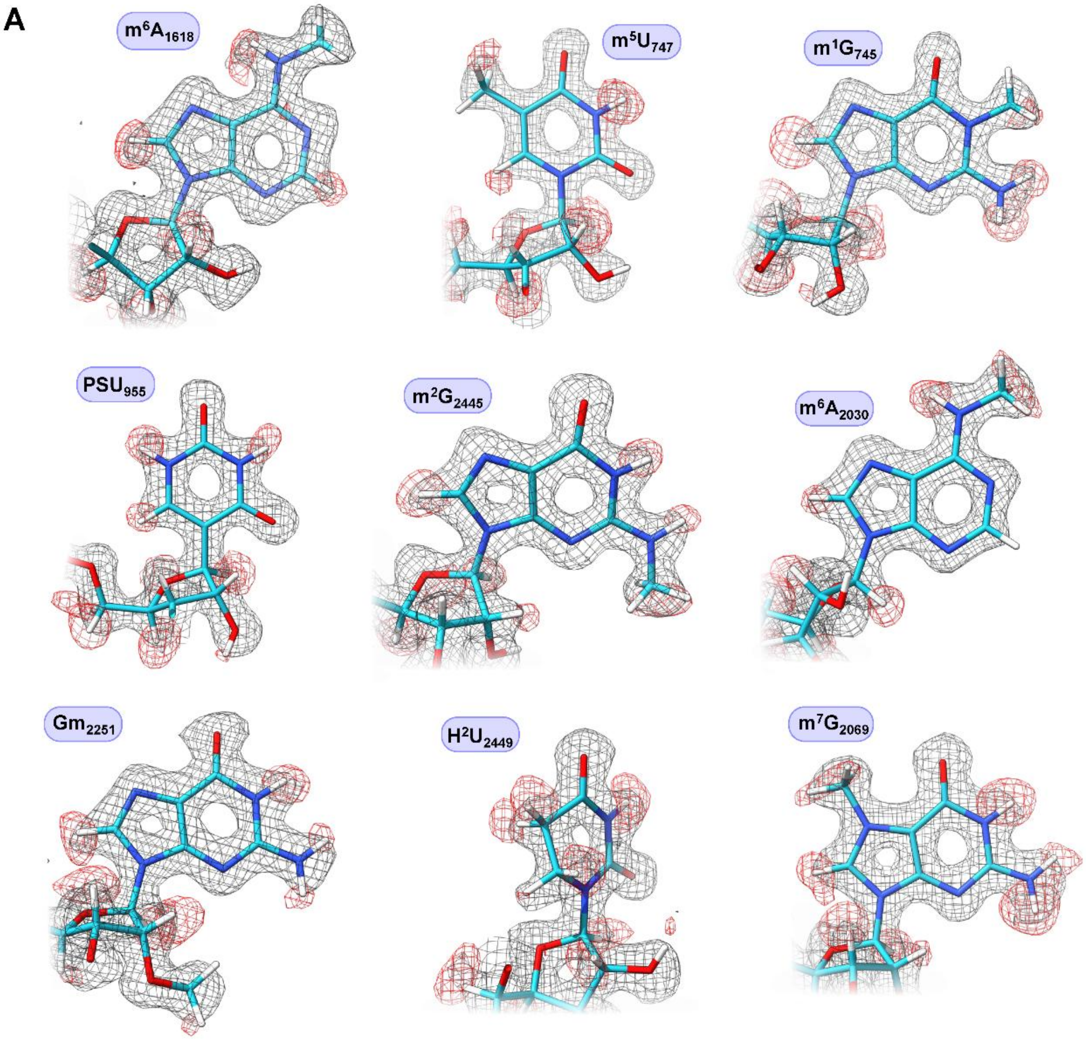


**Extended Data Fig. 9.** **Hydrogens on modified rRNA residues**. **(A)** Examples of modified rRNA nucleobases in the 50S with hydrogen density overlaid on the sharpened EM map.

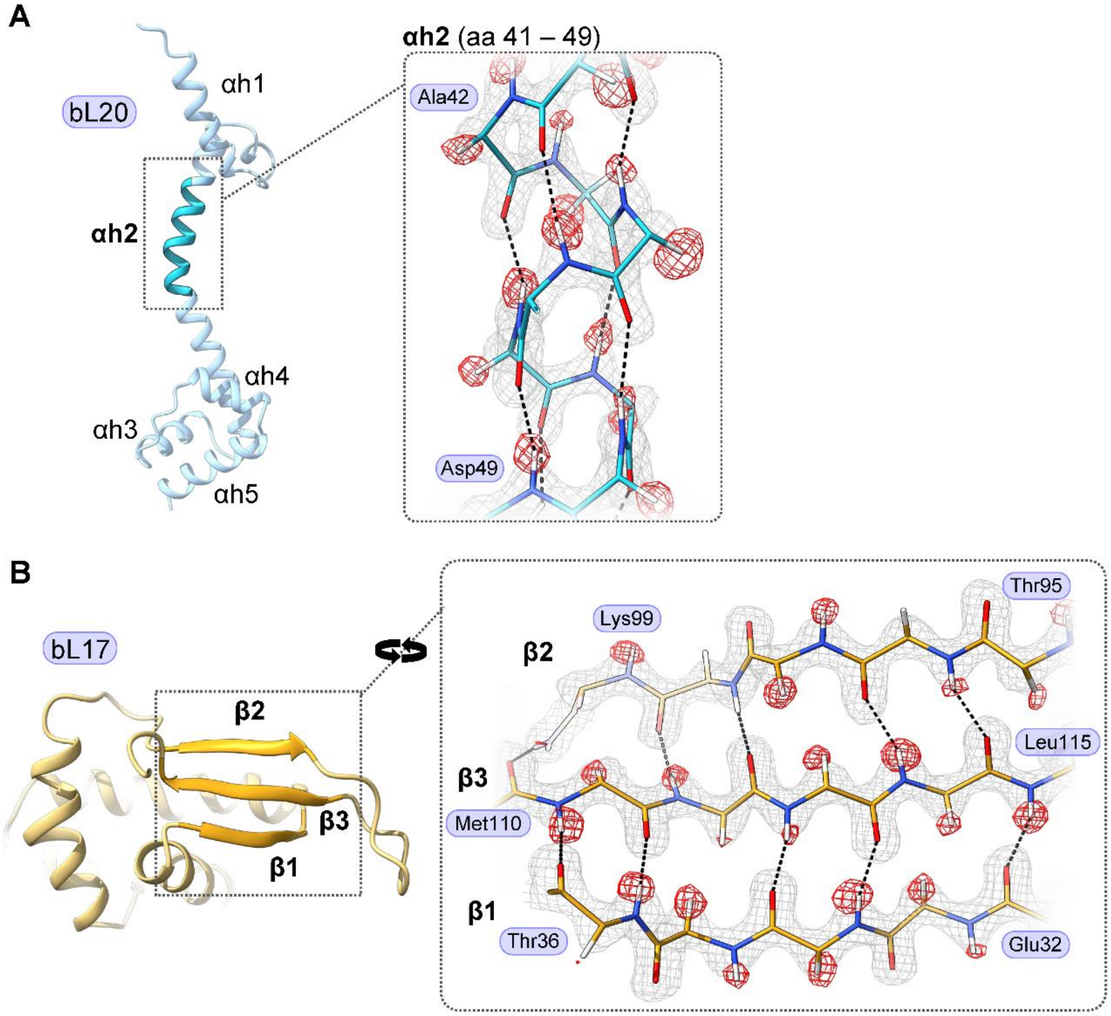


**Extended Data Fig. 10. Hydrogens involved in r-protein secondary structure. (A)** Hydrogen-bond network within an α-helix. Inset shows a close-up of αh2 of bL20 with the $Fo\text{-}Fc_m$ density overlaid on the sharpened EM map. **(B)** Backbone hydrogen bond network within a β-sheet of bL17. In both panels, side chains were omitted for clarity.

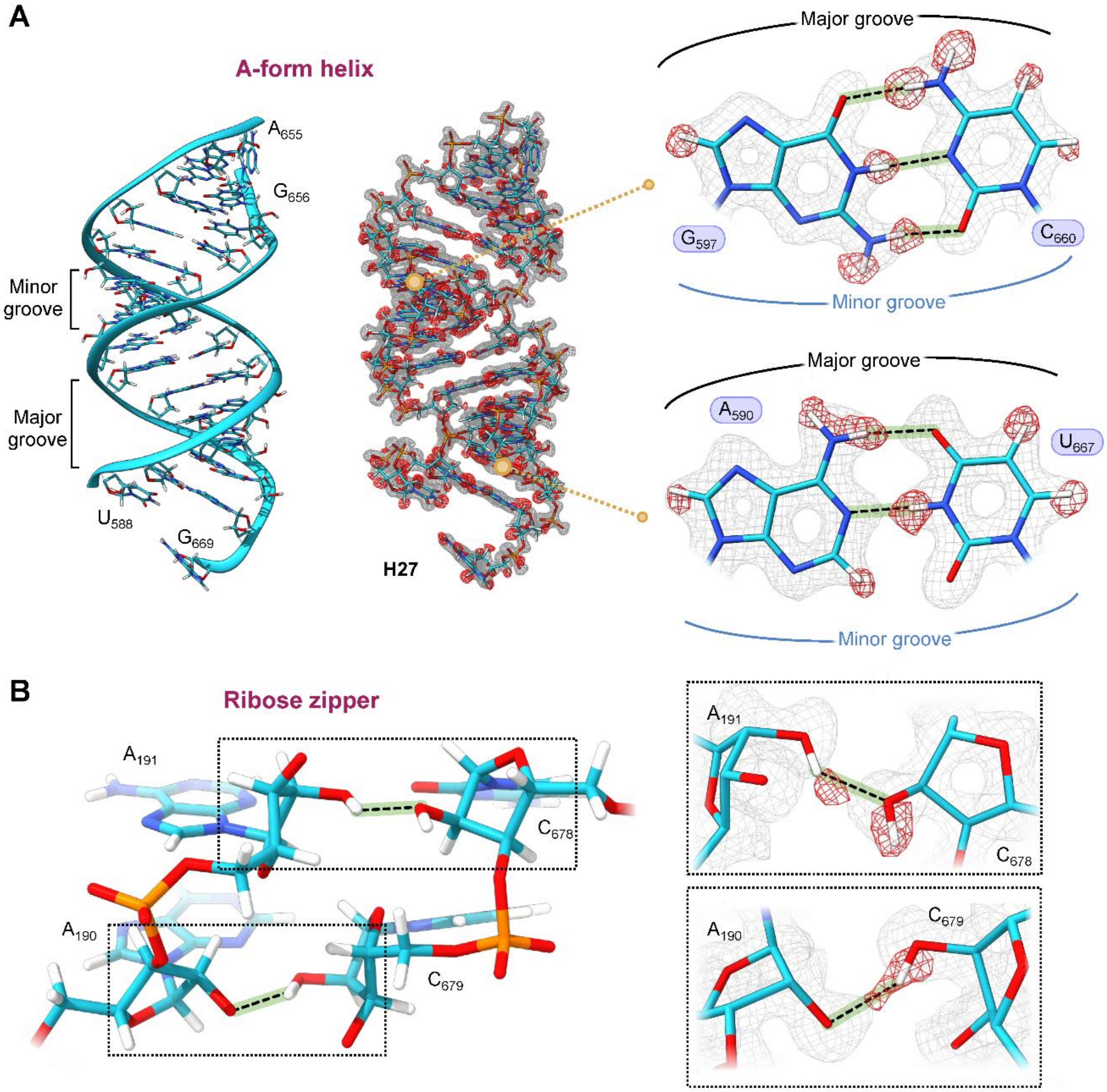



**Extended Data Fig. 11. Hydrogen bonding in rRNA secondary and tertiary structures. (A)** Left, overview of A-form rRNA helix 27 (H27). Right, representative G=C and A-U Watson–Crick pairs and their hydrogen bonds that stabilize the helical structure. **(B)** Left, atomic model of a ribose zipper. Right, enlarged views of the boxed regions, with only the ribose 2′-OH hydrogens displayed for clarity, highlighting the identified hydrogen bond donor and acceptor in the ribose zipper. The $A_{190}$ HO2’ atom could not be identified in the *Fo-Fc* map.

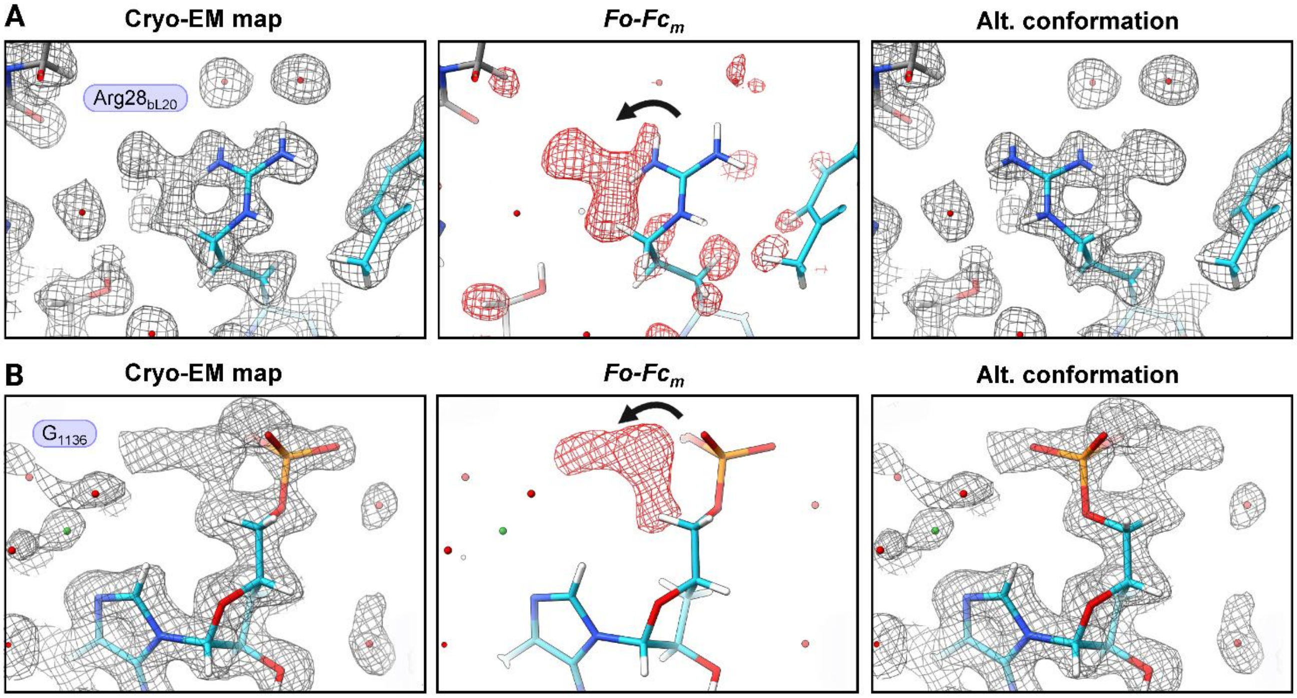



**Extended Data Fig. 12. $Fo$-$Fc_m$ difference maps reveal alternate amino acid and rRNA conformations.** **(A)** The cryo-EM map (left) shows additional density corresponding to an alternate (Alt.) Arg28 conformation in bL20, which is highlighted in the $Fo$-$Fc_m$ difference map (middle). The right inset shows the modelled alternate position of the Arg28 side chain. **(B)** Difference map marks an alternate conformation of the solvent-exposed phosphate backbone of $G_{1136}$.

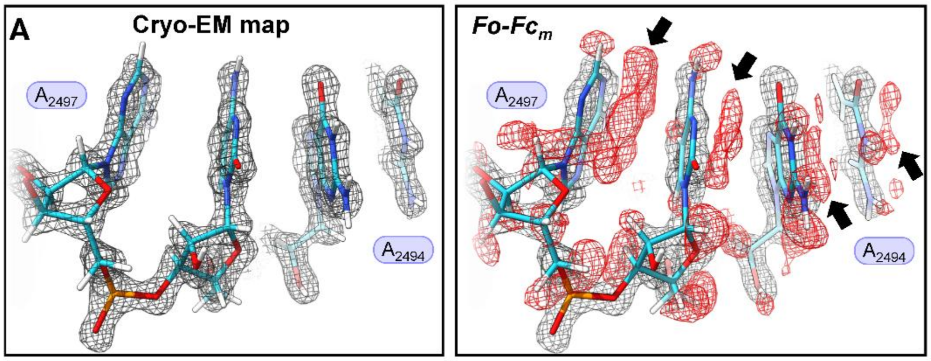


**Extended Data Fig. 13. $Fo\text{-}Fc_m$ difference maps reveal discrete conformational changes within a stack of RNA bases. (A)** $Fo\text{-}Fc_m$ maps highlight conformational shifts within a stack of rRNA bases that are not visible in the native cryo-EM maps highlighting the utility of the *Servalcat* difference maps.

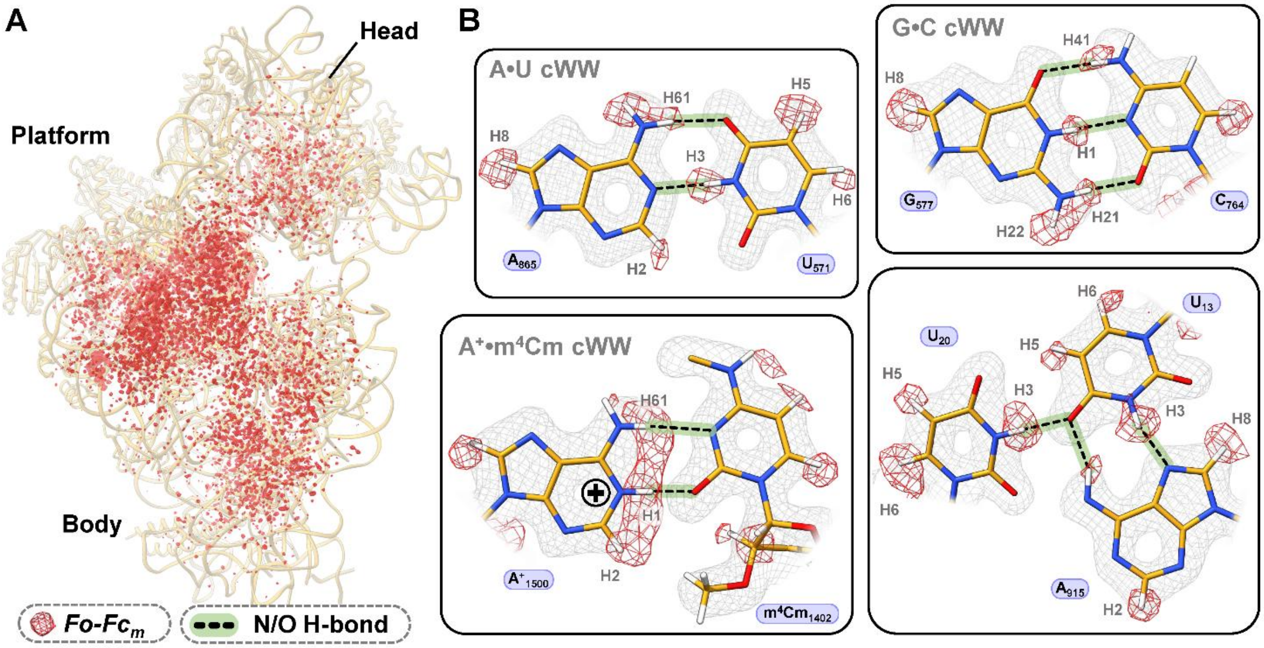


**Extended Data Fig. 14. Hydrogen densities observed in the small subunit. (A)** Overview of the positive hydrogen densities overlaid on the 30S model. **(B)** Insets show diverse base-pairing interactions between nucleobases in the small subunit. The protonated $A^+_{1500}$ in the decoding center shows clear hydrogen density located on the $A^+$ Watson-Crick edge providing direct evidence of a hydrogen on the N1 atom.

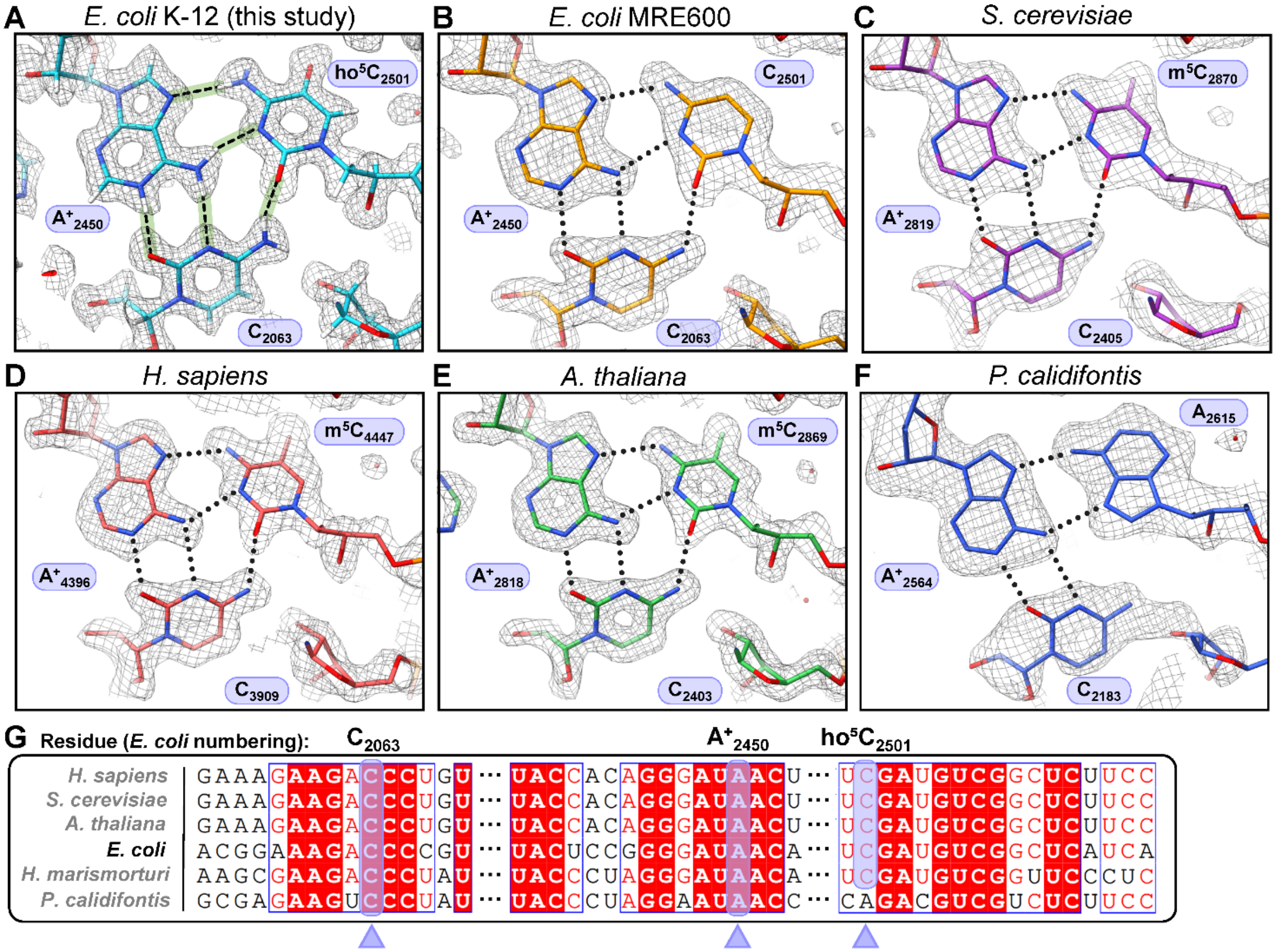



**Extended Data Fig. 15. Structural conservation from bacteria to humans of the PTC $A^+$•C wobble pair and associated base triple. (A)** $ho^5C[A^+•C]$ base triple observed in our model where hydrogens were assigned based on the $Fo\text{-}Fc_m$ densities. (**B-F)** Insets showing a PTC base triple model. In all instances, the presence of a protonated $A^+$ nucleobase could have been inferred from the A•C wobble pair geometry. In the absence of assigned hydrogens, the hydrogen bonds are inferred and shown by a simple dotted line. These views are derived from the 7K00 (res. 1.99 Å), 8CCS (res. 1.97 Å), 8QOI (res. 1.90 Å), 9H3G (res: 1.82 Å), and 9E71 (res. 2.36 Å) high-resolution PDB models. **(G)** Sequence alignment showing the sequence conservation of the base triplet shown in (A)-(F). In eukaryotes, the bacterial $ho^5C$ modified nucleotide is often a $m^5C$. The archaea *P. calidifontis*, is the only documented example where the $C•[A^+•C]$ is a $A•[A^+•C]$.

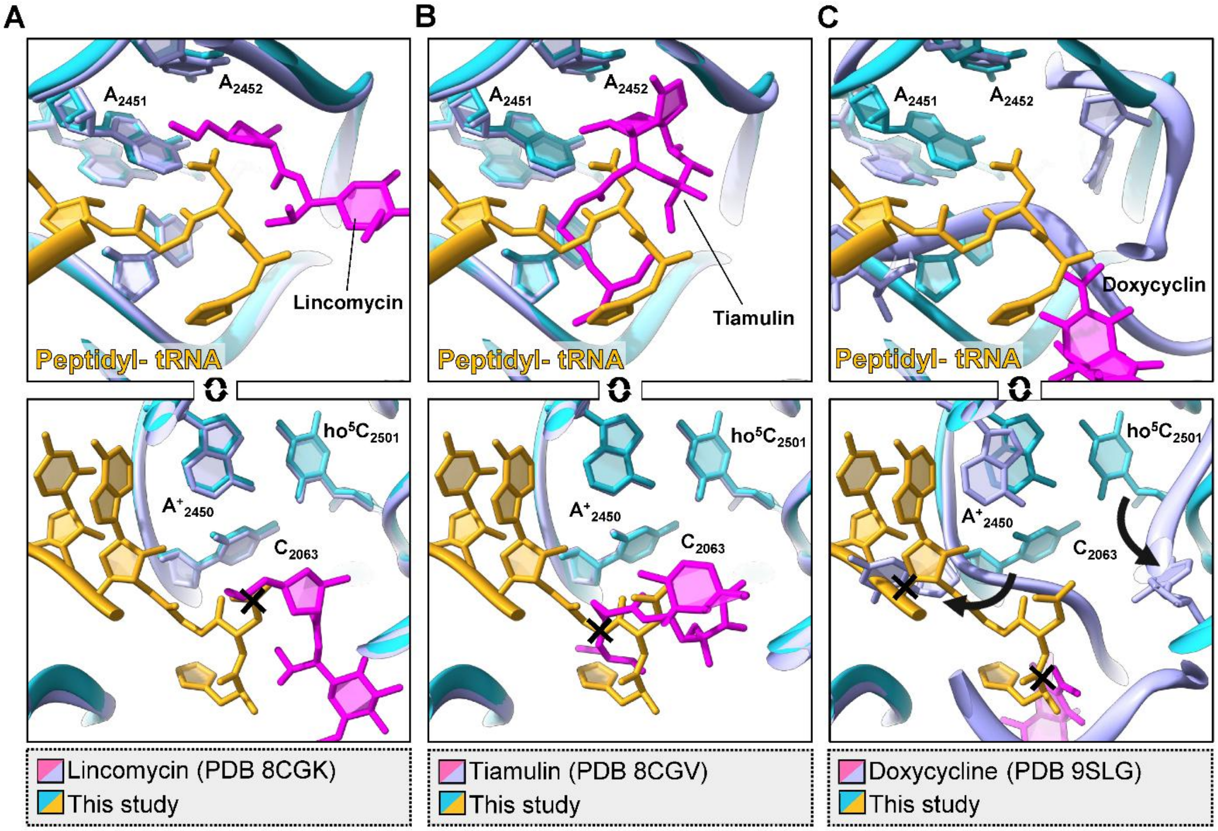



**Extended Data Fig. 16. Doxycycline binding in the exit tunnel disrupts the conserved PTC $A^+•C$ pair.** **(A-B)** Structures of the ribosome with Lincomycin and Tiamulin bound to the PTC compared to our structure. The base triple is maintained in both antibiotic-bound structures. **(C)** Structure of Doxycycline bound to the PTC compared to our structure. The base triple is broken by Doxycycline. These views are derived from the 8CGK (res. 1.64 Å), 8CGV (res. 1.66 Å), 9SLG (res. 2.16 Å) PDB models. The black “X” marks steric clashes.

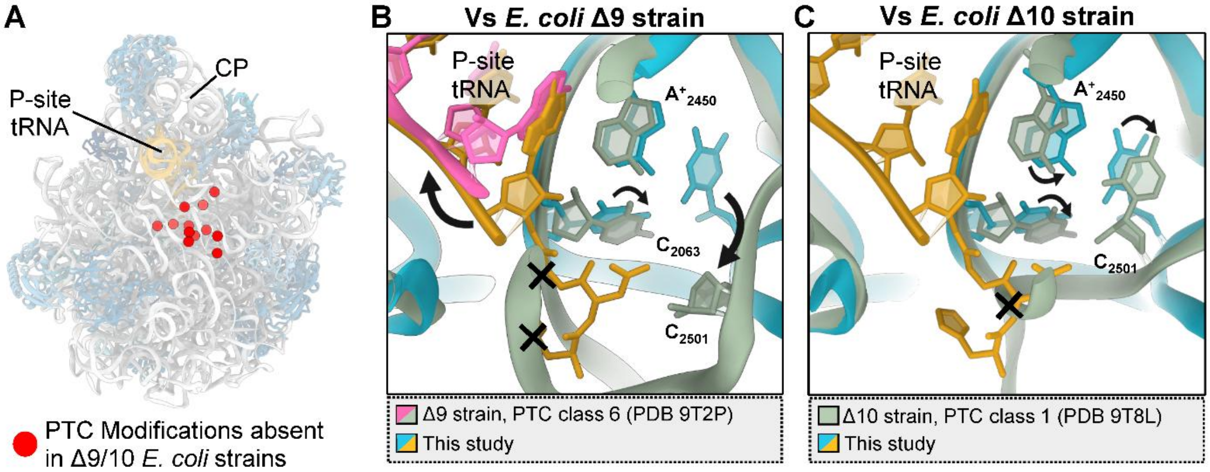


**Extended Data Fig. 17. Comparison of the PTC base triple with misfolded PTC structures from *E. coli* Δ9/10 strains. (A)** Location of modified nucleotides absent in the Δ9/10 *E. coli* strains mapped to the model of the 50S subunit (left). **(B-C)** Comparison of the PTC base triplet from our structure to the misfolded Δ9/10 strain PTC. Black ‘X’ indicates a steric clash.

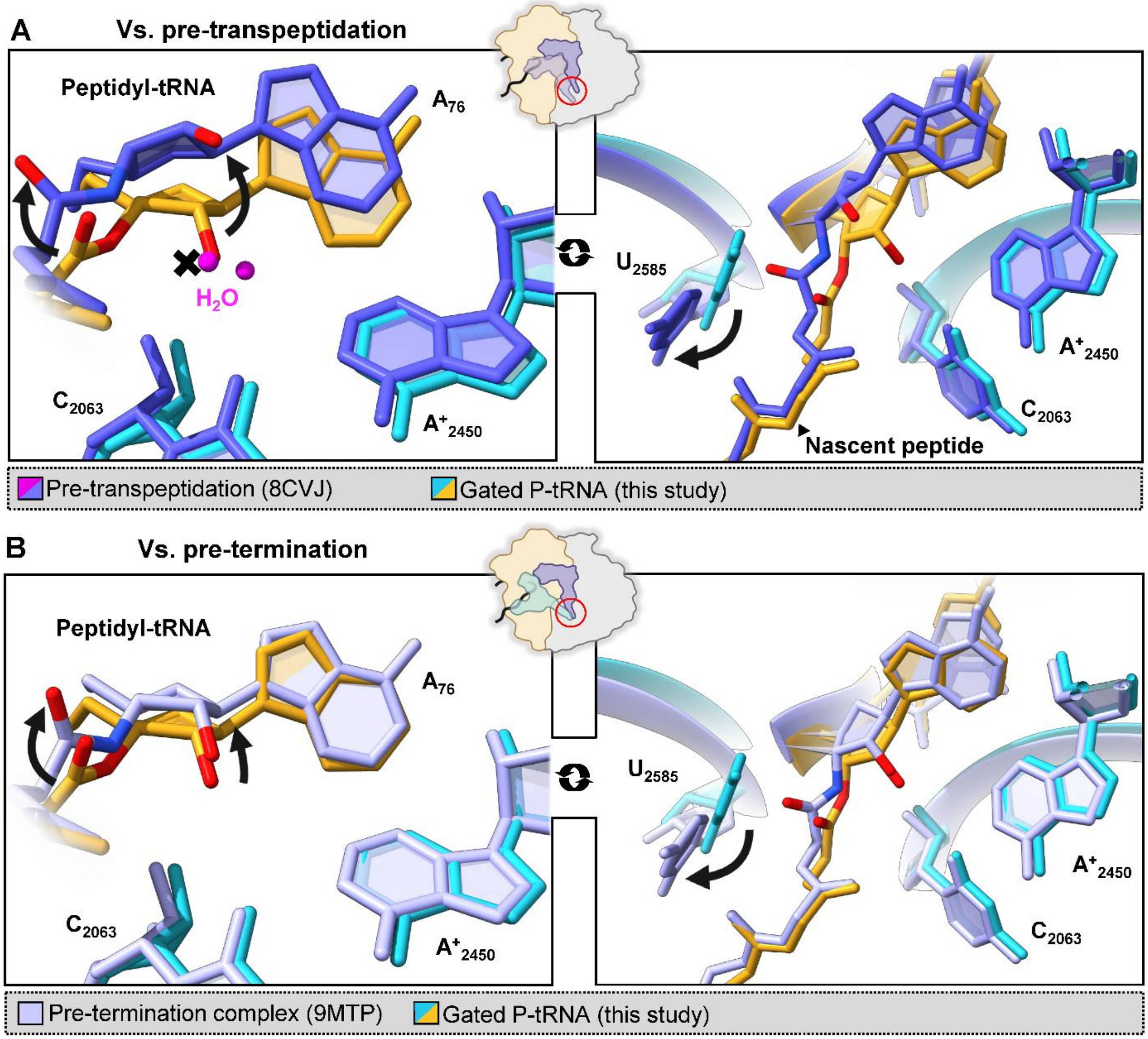



**Extended Data Fig. 18. The P-tRNA adopts a distinct conformation compared to pre-attack states.** **(A)** Comparison of the position and ribose pucker of peptidyl-tRNA residue $A_{76}$ in this structure with a pre-peptide bond formation state containing an A-site tRNA (PDB 8CVJ). Arrows indicate the displacement of the peptidyl-tRNA relative to the pre-peptide bond formation state. The black “X” indicates a steric clash between a water molecule observed in the pre-peptide bond formation state and the P-site tRNA in this structure**.** **(B)** Comparison of the position and ribose pucker of peptidyl-tRNA residue $A_{76}$ in this structure with a pre-termination complex containing a release factor in the A-site (PDB 9MTP). Arrows indicate the displacement of the peptidyl-tRNA relative to the pre-termination state.

**Table S1. Cryo-EM data collection, refinement and validation statistics**. The refinement statistics are collected for both the *Phenix* and the *Servalcat* programs. The clashscore is calculated by using the *phenix.clashscore* module with the *keep_hydrogens=True* and *nuclear=True* options.

| | **Dataset 1 (Super-res)** | **Dataset 2** | | |
|---|---|---|---|---|
| | **70S Consensus** | **70S Consensus** | **50S Focused** | **30S Focused** |
| EMDB code | EMD-XXXXX | EMD-XXXXX | EMD-XXXXX | EMD-XXXXX |
| PDB code | - | - | PDB XXXX | XXXX |
| **Data collection and processing** | | | | |
| Nominal magnification | 165,000 x | 215,000 x | 215,000 x | 215,000 x |
| Voltage (kV) | 300 | 300 | 300 | 300 |
| Electron exposure ($e^{–}/Å^2$) | 40 | 40 | 40 | 40 |
| Defocus range (μm) | -0.5 to -1.5 | -0.5 to -1.5 | -0.5 to -1.5 | -0.5 to -1.5 |
| Pixel size (Å) | 0.731 (0.503) | 0.5768 | 0.5768 | 0.5768 |
| Initial particle images (no.) | 2,785,578 | 2,733,296 | 2,733,296 | 2,733,296 |
| Final particle images (no.) | 1,984,321 | 2,148,451 | 2,148,451 | 2,148,451 |
| Symmetry Imposed | C1 | C1 | C1 | C1 |
| Map resolution at FSC=0.143 | 1.37 Å | 1.3 Å | 1.3 Å | 1.62 Å |
| **Structure refinement in PHENIX 1.21.2** | | | | |
| Model resolution at FSC=0.5 | – | – | 1.38 | 1.7 |
| $CC_{mask}$ | – | – | 0.95 | 0.93 |
| Map sharpening B factor ($Å^2$) | -22.1 | -19.5 | -20 | -30.8 |
| Model composition | | | | |
| Non-hydrogen ribosome atoms | – | – | 89,067 | 53,289 |
| rRNA atoms | – | – | 63,268 | 34,079 |
| r-protein atoms | – | – | 25,799 | 19,210 |
| $Mg^{2+}$ | – | – | 318 | 105 |
| $K^+$ | – | – | 229 | 110 |
| $H_2O$ | – | – | 9,995 | 5,373 |
| B-factors min/max/mean ($Å^2$) | | | | |
| rRNA | – | – | 4.7/356/39.2 | 8.5/298.1/53.9 |
| r-protein | – | – | 14.2/298.1/53.9 | 14.2/175.4/60.7 |
| RMSD | | | | |
| Bond lengths (Å) | – | – | 0.006 | 0.008 |
| Bond angles (°) | – | – | 1.119 | 1.123 |
| **Validation** | | | | |
| MolProbity score with model Hyd. | – | – | 0.82 | 1.10 |
| Clashscore with model Hyd. | – | – | 0.57 | 1.06 |
| Ramachandran plot | | | | |
| Favored (%) | – | – | 97.19 | 97.33 |
| Allowed (%) | – | – | 2.78 | 2.62 |
| Outliers (%) | – | – | 0.03 | 0.04 |
| Validation (RNA) | – | – | | |
| Good sugar pucker (%) | – | – | 99.52 | 99.75 |
| Good backbone (%) | – | – | 90.40 | 89.00 |
| Backbone outliers (%) | – | – | 9.57 | 10.75 |
| Poor backbone outliers (%) | – | – | 3.54 | 0.25 |

**Table S2. Hydrogen count in the 30S and 50S subunits.** The considered hydrogen atoms are covalently attached to heavy atoms having B-factors below 40 $Å^2$ and density values above 1.0. Note that no mobile hydrogens were added to the 30S with a slightly lower resolution.

| | 30S (1.62 Å) | 50S (1.3 Å) | Total |
| --- | --- | --- | --- |
| Heavy atoms (with B-factors < 40 $Å^2$) | 53,289 (24,980) | 89,067 (52,825) | 142,356 (77,805) |
| Hydrogens (retained) | ≈37,900 (10,746) | ≈60,500 (36,095) | ≈98,400 (46,841) |
| rRNA + AA residues (with B-factors < 40 $Å^2$) | 3,996 (1,755) | 6,670 (4,666) | 10,666 (6,421) |
| rRNA + AA with at least one hydrogen | 1,997 | 4,677 | 6,674 |
| rRNA + AA with all hydrogens | 761 | 2,510 | 3,271 |
| rRNA residues (with B-factors < 40 $Å^2$) | 1,588 (867) | 2,946 (2,250) | 4,534 (3,117) |
| Nucleotides with at least one hydrogen | 1,002 | 2,335 | 3,337 |
| Nucleotides with all hydrogens | 285 | 1,290 | 1,575 |
| r-protein residues (with B-factors < 40 $Å^2$) | 2,408 (888) | 3,274 (2,416) | 5,682 (3,304) |
| AA with at least one hydrogen | 955 | 2,342 | 3,297 |
| AA with all hydrogens | 476 | 1,220 | 1,696 |

**Table S3. Count of His/Asn/Gln ring and amide groups.** For these atoms, the orientation and protonation states were determined based on *Fo-Fc* density values. Hydrogens were only assigned on heavy atoms of residues that display a B-factor value below 40 $Å^2$ and when the calculated *Fo-Fc* density for the covalently linked hydrogens is above 1.0.

| Count | 30S (1.62 Å) | 50S (1.3 Å) | Total |
| --- | --- | --- | --- |
| Total of His (with B-factors < 40 $Å^2$) | 58 (13) | 78 (59) | 136 (72) |
| Neutral $N^{\pi}$ tautomer (hydrogen on ND1) | 3 | 8 | 11 |
| Neutral $N^{\tau}$ tautomer (hydrogen on NE2) | 3 | 16 | 19 |
| Charged (hydrogens on ND1 and NE2) | 1 | 4 | 5 |
| Charged (H-bond to ND1) | 0 | 5 | 5 |
| Charged (H-bond to NE2) | 0 | 6 | 6 |
| Charged (zero H-bonds) | 1 | 2 | 3 |
| Orientation defined by H-bonds | 22 | 12 | 34 |
| Undefined orientation (UNX) | 28 | 15 | 87 |
| Total of Asn/Gln (with B-factors < 40 $Å^2$) | 166 (27) | 223 (102) | 389 (129) |
| Orientation defined by two $NH_2$ densities | 13 | 62 | 78 |
| Orientation defined by at least one H-bond | 73 | 67 | 140 |
| Undefined orientation (UNX) | 80 | 94 | 174 |

**Table S4. Count of hydrogens belonging to mobile hydroxyl/thiol and methyl/ammonium groups.** Hydrogens were only assigned on heavy atoms of residues that display a B-factor value below 40 $Å^2$ and when the calculated *Fo-Fc* density for the covalently linked hydrogens is above 1.0. We refrained from assigning mobile hydrogens for the lower resolution 30S subunit since, after inspection, clear density patterns are the exception.

| Count | 30S (1.62 Å) | 50S (1.3 Å) |
| --- | --- | --- |
| Total of $NH_3^+$ groups (with B-factors < 40 $Å^2$) | 209 (16) | 335 (123) |
| With two hydrogens in density > 1.0 | – | 39 |
| With three hydrogens in density > 1.0 | – | 36 |
| Number of formed H-bonds | – | 116 |
| Total of $CH_3$ groups (with B-factors < 40 $Å^2$) | 1487 (367) | 2036 (1253) |
| With two hydrogens in density > 1.0 | – | 349 |
| With three hydrogens in density > 1.0 | – | 444 |
| Total of rRNA 2’OH groups (with B-factors < 40 $Å^2$) | 1587 (745) | 2943 (2140) |
| With hydrogen in density > 1.0 | – | 1422 |
| As a H-bond donor | – | 372 |
| Total of r-protein OH groups (with B-factors < 40 $Å^2$) | 293 (67) | 376 (226) |
| With hydrogen in density > 1.0 | – | 98 |
| As a H-bond donor | – | 48 |
| Total of r-protein SH groups (with B-factors < 40 $Å^2$) | 15 (3) | 17 (10) |
| With hydrogen in density > 1.0 | – | 7 |
| As a H-bond donor | – | 3 |
